# Integrative transcriptomic and microRNA analysis of a conserved host ER stress module in Zika and dengue virus infection

**DOI:** 10.64898/2026.12.15.774074

**Authors:** Somenath Dutta, Jaykishan Solanki, Sudipta Sardar, Alok Tiwari, Divya Mishra, Sun Gu Lee

## Abstract

Conserved host responses to Zika virus (ZIKV) and dengue virus (DENV) may inform host-target prioritization, yet cross-virus reproducibility and upstream regulation remain uncertain. We reanalyzed virus-inclusive single-cell RNA sequencing and three bulk RNA-seq series (40 libraries; six infection contrasts) spanning neural progenitor, hepatic-lineage, and immune contexts. A four-tier framework assessed cross-virus overlap, directionality, effect-size concordance, and functional enrichment. In neural progenitor cells, ZIKV and DENV shared 856 strictly differentially expressed genes with 95.56% directional agreement; a cross-study hepatic-lineage comparison showed 14.28-fold enrichment of overlap and complete directional concordance. Sequential integration identified eight co-upregulated genes associated with endoplasmic-reticulum proteostasis, integrated stress signaling, and metabolic adaptation. The 18-gene precursor signature showed descriptively higher activity in infected Huh7.5 cells (two replicates per condition), whereas infected-versus-mock activity in donor-matched dendritic cells increased modestly (FDR = 0.017). Among 239 literature-curated downregulated microRNAs (miRNAs), 17 were reported in both infection contexts; eight of these had 11 experimentally supported interactions with six module genes. Screening those eight miRNAs identified 112 seed-compatible sites across three viral references; reciprocal screening retained 23 virus-specific miRNAs with predicted cross-virus sites. Drug–gene mapping identified nine candidate compounds for experimental perturbation. These findings prioritize a reproducible host stress-response module while distinguishing UPR/ISR-associated transcriptional responses from hypothesized miRNA regulation; viral-RNA binding and drug effects remain unvalidated.

## 1 Introduction

Dengue virus (DENV) and Zika virus (ZIKV) are closely related mosquito-borne flaviviruses with substantial global health impact (World Health Organization, n.d.).DENV causes hundreds of millions of infections annually and can progress to vascular leakage, hemorrhage, and shock, whereas ZIKV acquired particular public-health importance because maternal infection can cause congenital abnormalities and neurological disease (Bhatt et al., 2013; Rasmussen et al., 2016). Despite related genome organization and replication strategies, the two viruses produce markedly different clinical phenotypes. This combination of shared virology and divergent disease makes cross-virus host-response analysis valuable: a response reproducibly observed across viruses and experimental models is more likely to represent a conserved component of cellular adaptation to flaviviral infection than a dataset-specific effect.

No approved antiviral therapy is currently available for either Zika virus (ZIKV) or dengue virus (DENV), although licensed dengue vaccines are available in several countries for prevention in defined populations (Tripathi et al., 2025). Direct-acting antivirals against flaviviruses have proved difficult to develop. Candidates targeting viral enzymes such as the RNA-dependent RNA polymerase and NS3 protease have shown limited clinical progress (Mateo et al., 2015), while newer mechanisms have also entered clinical evaluation. Notably, mosnodenvir (formerly JNJ-1802), a dengue antiviral that inhibits the NS3–NS4B interaction, showed antiviral activity in a Phase 2a controlled human-infection study(Durbin et al., 2025). These developments illustrate both the continuing interest in direct-acting dengue antivirals and the challenges of advancing them through clinical development. Host-directed therapy therefore offers a complementary strategy by targeting cellular processes associated with infection. Two properties would make such a target particularly attractive: consistent engagement across viruses, potentially enabling broader applicability, and the potential for pharmacological perturbation using compounds with existing biological or clinical characterization (Zakaria et al., 2018). Because flavivirus infection engages coordinated host-response programmes, simultaneous or complementary perturbation of multiple components may provide an additional strategy for investigating these dependencies; however, whether multi-target perturbation offers an advantage over individual-target modulation requires experimental evaluation. A conserved host programme engaged by both ZIKV and DENV would satisfy the first criterion; whether its components can be pharmacologically perturbed is examined here as a hypothesis-generating analysis.

Despite this clinical urgency, the host molecular programmes that are genuinely shared between ZIKV and DENV, as opposed to those that are virus-specific, have not been delineated with the resolution needed to support diagnosis or intervention (Carlin and Shresta, 2019). Most transcriptomic studies of flavivirus infection have examined a single virus in isolation, and bulk RNA-seq compounds the interpretive challenge by averaging expression across mixed cell populations, potentially obscuring infection-associated signals through contributions from transcriptionally distinct bystander cells (Carlin and Shresta, 2019; Luecken and Theis, 2019). The field consequently possesses many disease-specific gene lists but few robust, cross-validated descriptions of convergent flaviviral pathogenesis, and almost no account of the upstream regulators that might enforce such convergence (Carlin and Shresta, 2019). Single-cell transcriptomics is well suited to this problem because intracellular viral RNA and host transcription can be measured in the same cell, exposing heterogeneity that is averaged out in bulk profiles (Zanini et al., 2018; Luecken and Theis, 2019). Virus-inclusive single-cell RNA sequencing of flavivirus-infected Huh7 cells has demonstrated large cell-to-cell differences in viral burden and identified host pathways related to endoplasmic-reticulum (ER) protein handling, membrane trafficking, and stress responses (Zanini et al., 2018). Bulk transcriptomic datasets provide complementary validation across larger populations and different biological contexts; neural progenitor-cell profiling, for example, has shown that Asian- and African-lineage ZIKV and DENV produce both shared and strain-specific transcriptional effects (Zhang et al., 2016). Integrating the two data types can therefore distinguish robust cross-virus signals from effects driven by a single model (Zhang et al., 2016; Zanini et al., 2018).

A recurring feature of flavivirus infection is perturbation of the endoplasmic reticulum (ER) and cellular stress-response machinery (BlÃ¡zquez et al., 2014). Flaviviral polyproteins are synthesized and processed on ER-associated membranes, while viral replication remodels intracellular membranes and competes for metabolic resources (Neufeldt et al., 2018). The unfolded protein response (UPR) and integrated stress response (ISR) connect ER protein-folding load, amino-acid availability, redox state, translation, apoptosis, and growth control (Walter and Ron, 2011; Pakos-Zebrucka et al., 2016). These pathways are not uniformly beneficial or detrimental to the virus; their consequences vary with infection stage, cell type, and response magnitude (BlÃ¡zquez et al., 2014; Neufeldt et al., 2018). Canonical transcriptional activation through UPR/ISR-associated transcription factors, including ATF4, CHOP/DDIT3, and XBP1, therefore provides an immediate mechanistic explanation for induction of many stress-response genes identified in flavivirus infection. We did not seek to replace this transcriptional model; rather, we asked whether infection-associated changes in microRNAs could provide an additional post-transcriptional layer that modulates the magnitude, persistence, or coordination of this stress programme. Accordingly, genes retained through single-cell and bulk transcriptomic integration were treated as a coordinated transcriptional module rather than partitioned a priori into presumed virus-beneficial and virus-restrictive classes, and the miRNA analysis was subsequently used to investigate a complementary regulatory layer acting on that module.

MicroRNAs (miRNAs) provide a compelling regulatory layer for such a module. A single miRNA can regulate multiple host transcripts, and one transcript may be influenced by multiple miRNAs. During RNA-virus infection, changes in miRNA abundance can reshape host immunity, stress adaptation, metabolism, and cell survival, and some miRNAs may additionally recognize viral RNA directly (Trobaugh and Klimstra, 2017). During flavivirus infection, specific host miRNAs have been reported as downregulated, potentially altering the regulation of host stress-response genes while viral RNA accumulates in the cytosol. Restoration of such miRNAs could potentially influence two complementary regulatory layers: modulation of host stress-response genes through miRNA–target relationships and, for miRNAs with compatible viral sequences, direct interaction with viral RNA (Dutta et al., 2026b). The latter represents a candidate regulatory mechanism and requires experimental confirmation of viral-RNA binding and functional effects. Dutta and colleagues compiled and computationally prioritized human miRNAs associated with ZIKV infection, emphasizing that individual miRNAs might simultaneously influence host pathways and viral RNA (Dutta et al., 2026b); their subsequent miRNAProtPred framework formalised sequence-based screening using seed complementarity and thermodynamic criteria (Dutta et al., 2026a).

The objective of this study was to determine whether miRNA dysregulation could provide a coherent regulatory framework for a host transcriptional programme shared by ZIKV and DENV. We hypothesized that infection-associated downregulation of specific host miRNAs could represent an additional regulatory mechanism contributing to coordinated host-gene responses during flavivirus infection. To test this hypothesis, we first applied an explicitly documented transcriptomic selection framework to identify host genes consistently regulated across ZIKV and DENV without prespecifying the direction of differential expression. We then assessed the resulting transcriptional module across directly infected, bystander, and mock conditions; mapped infection-associated miRNAs to experimentally supported host targets; evaluated sequence compatibility between selected miRNAs and viral RNA; and incorporated gene–compound associations as a supporting pharmacological prioritization analysis. This framework was designed to distinguish reproducible cross-virus transcriptional signals from dataset-specific effects while generating experimentally testable hypotheses concerning host regulation, miRNA involvement, and potential pharmacological perturbation.

## 2 Materials and methods

### 2.1 Study design and transcriptomic datasets

The study combined one virus-inclusive single-cell RNA-seq dataset and three independent bulk RNA-seq series (Table 1). The single-cell discovery dataset, GSE110496, comprised Huh7 cells infected with DENV-2 strain 16681 at multiplicities of infection (MOIs) of 1 and 10 or with ZIKV strain PRVABC59 at an MOI of 1, with cells collected at 4, 12, 24, and 48 h post-infection (Zanini et al., 2018). The source experiment comprised 2,260 cells distributed across 21 experimental strata, with each 384-well plate corresponding to a single experimental condition.

**Table 1.**
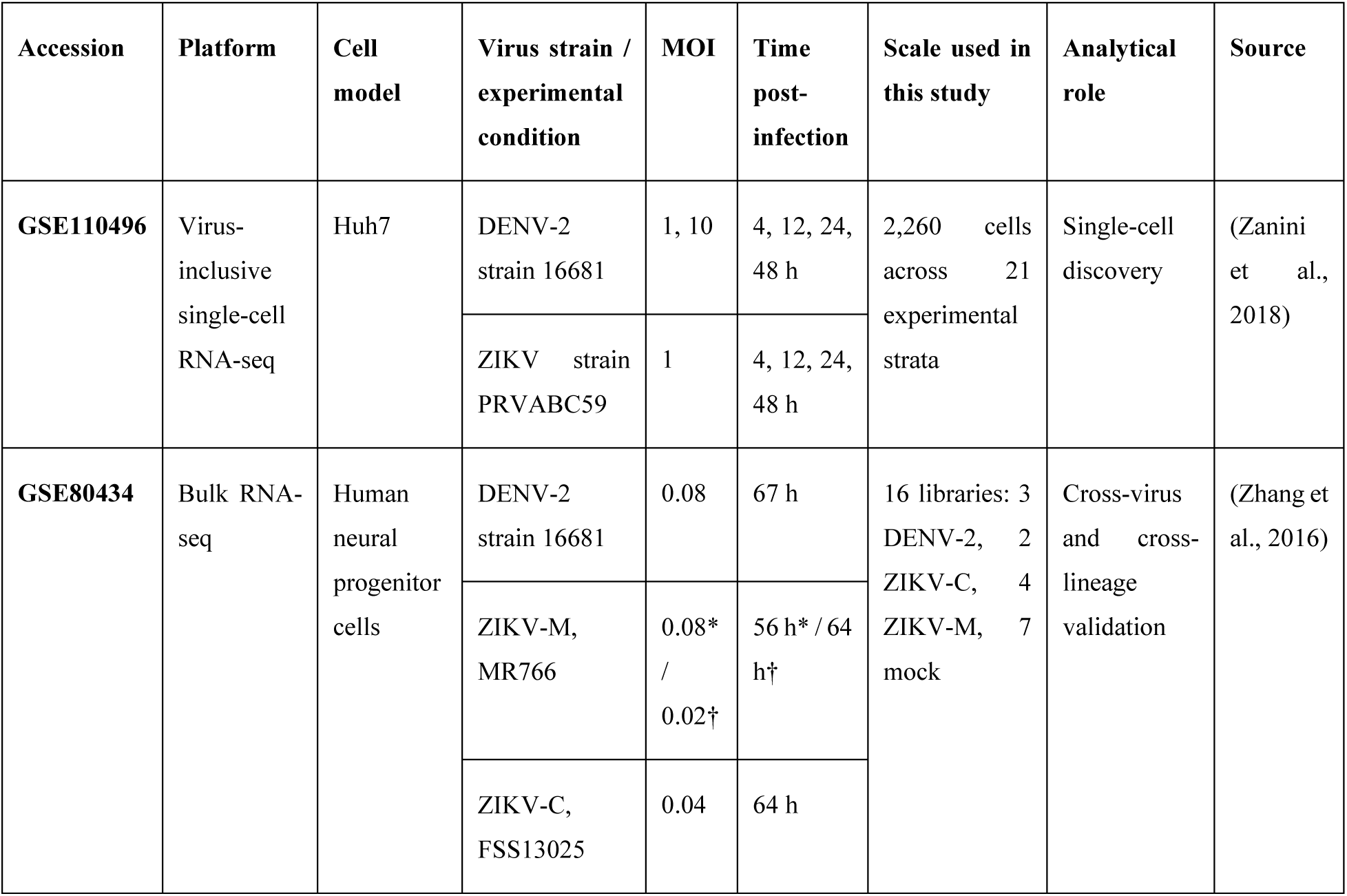
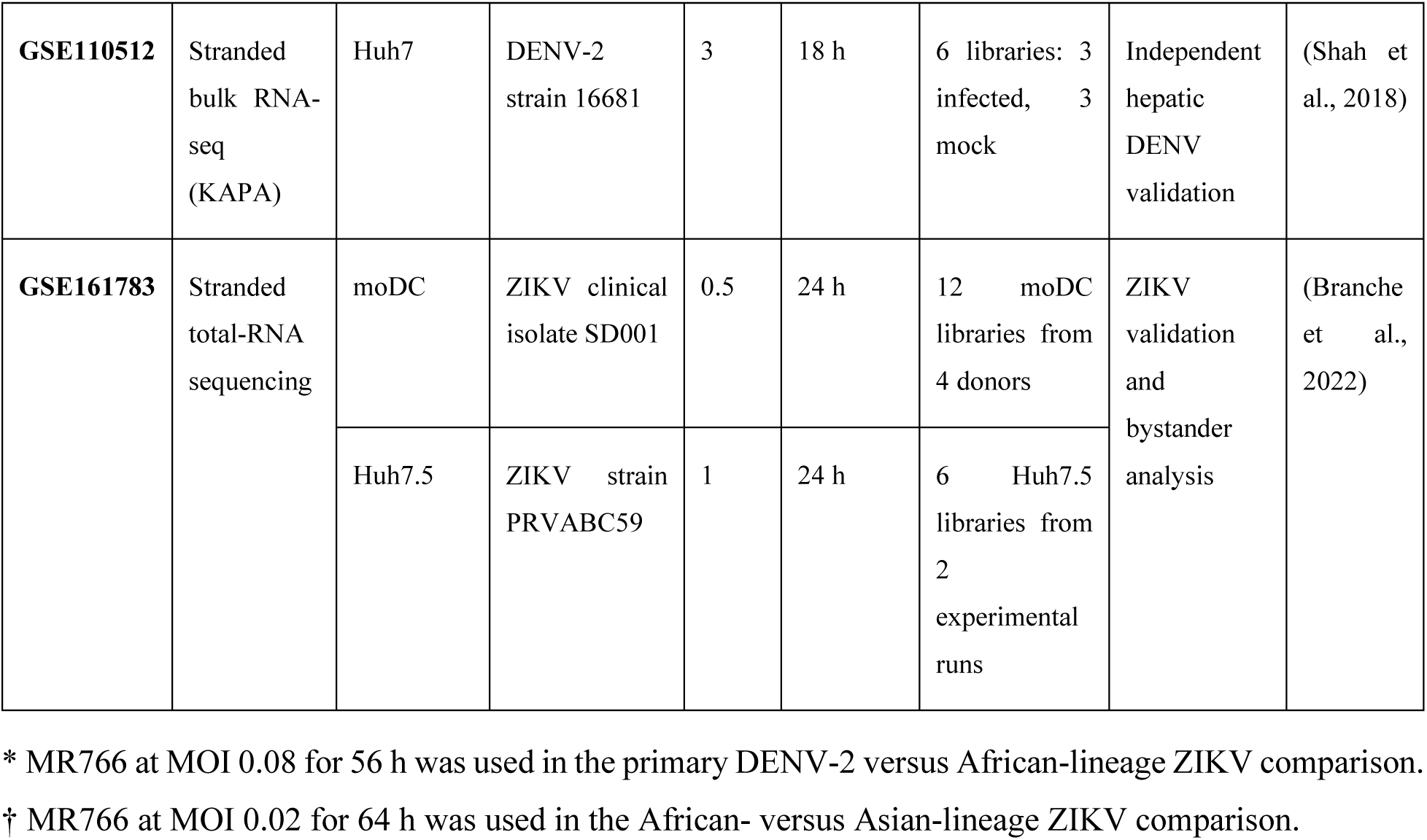
Transcriptomic datasets and their role in the integrated analysis.

Bulk transcriptomic validation used three independent series. GSE80434 comprised human neural progenitor cells exposed to DENV-2 strain 16681, African-lineage ZIKV strain MR766 (ZIKV-M), or Asian-lineage ZIKV strain FSS13025 (ZIKV-C). In the primary DENV-2/ZIKV-M comparison, DENV-2 was used at MOI 0.08 for 67 h and MR766 at MOI 0.08 for 56 h; in the ZIKV lineage comparison, MR766 and FSS13025 were used at MOIs of 0.02 and 0.04, respectively, for 64 h (Zhang et al., 2016). The DENV-2 contrast used three dedicated DENV-mock libraries (GSM2127240–GSM2127242), whereas the ZIKV contrasts used four separate mock libraries (GSM2127245–GSM2127248); therefore, the DENV and ZIKV effect estimates did not share a common mock-control group. GSE110512 comprised Huh7 cells infected with DENV-2 strain 16681 at MOI 3 and collected 18 h post-infection, with three infected and three mock libraries; the associated GEO metadata report stranded KAPA RNA-seq library preparation (Shah et al., 2018). GSE161783 comprised ZIKV-infected, uninfected-bystander, and mock conditions in monocyte-derived dendritic cells (moDCs) and Huh7.5 cells. The moDC arm used the clinical ZIKV isolate SD001 at MOI 0.5 for 24 h, whereas the Huh7.5 arm used ZIKV strain PRVABC59 at MOI 1 for 24 h (Branche et al., 2022). Across the three bulk RNA-seq series, 40 libraries were analyzed. Experimental strain, MOI, sampling time, sequencing configuration, and analytical role are summarized in Table 1.

For each bulk series, raw sequencing data were retrieved from the Sequence Read Archive and reprocessed through a common computational pipeline rather than using the processed expression matrices deposited with the original studies, which differed in genome build, quantification method, and annotation depth. Reads were aligned using HISAT2 (Kim et al., 2019), and quantified at the gene level using featureCounts (Liao et al., 2014). Raw integer featureCounts counts were used as input to DESeq2 for differential-expression testing (Love et al., 2014). Maximum-likelihood log2 fold-change estimates generated by DESeq2 were subsequently shrunk using the apeglm estimator (Zhu et al., 2019). The strict differential-expression criterion of adjusted P < 0.05 and |log2FC| > 1 was applied to these shrunken log2 fold-change estimates, which were also used for downstream gene ranking and cross-dataset effect-size analyses.

Variance-stabilizing transformation was performed separately using DESeq2 [vst(blind = FALSE)] to generate normalized expression matrices for visualization and sample-level analyses (Love et al., 2014). Ensembl release 109 identifiers were mapped to official HGNC gene symbols. Where multiple Ensembl identifiers mapped to the same HGNC symbol, the maximum VST value across redundant rows was retained when constructing gene-by-sample matrices for heatmaps, ssGSEA, and related expression-level analyses. These collapsed VST values were not used as input to DESeq2 differential-expression testing. Differentially expressed gene counts reported in this study therefore derive from the uniformly reprocessed raw-count data and the corresponding shrunken DESeq2 effect-size estimates and are not expected to match counts obtained from the processed expression files originally deposited with each series.

The overall analytical framework integrated single-cell and bulk transcriptomic analyses, cross-virus and cross-study hepatic-lineage validation, module-level pathway analysis, infection-associated miRNA integration, viral RNA sequence screening, and pharmacological mapping. An overview of the complete analytical workflow is presented in Figure 1.

**Figure 1.**
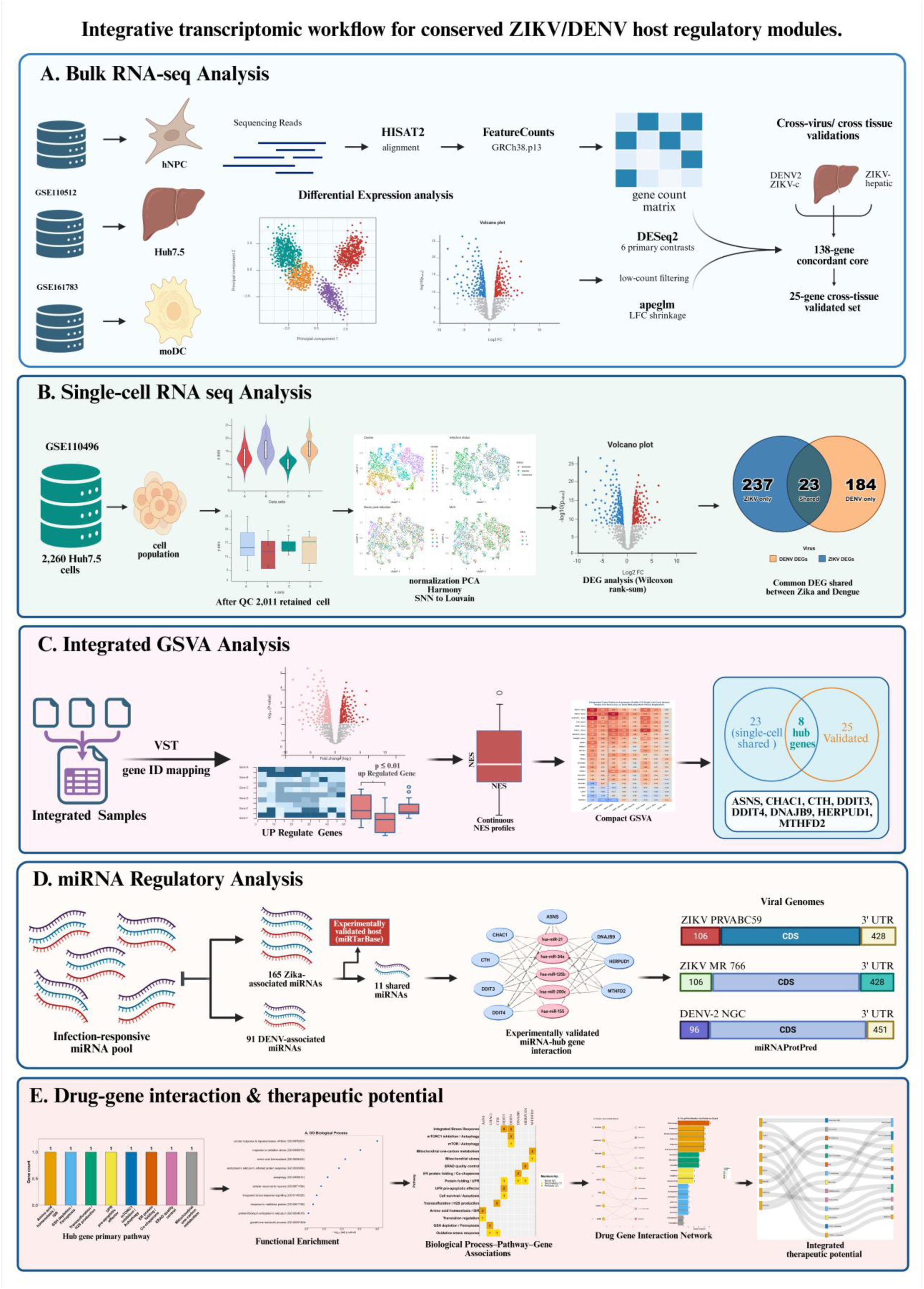
Integrative workflow for identification and regulatory characterization of a cross-virus host stress module in ZIKV and DENV infection. (A) Bulk RNA-seq processing, differential-expression analysis, cross-virus concordance, and hepatic-lineage validation. (B) Single-cell RNA-seq quality control, dimensional reduction, differential-expression analysis, and cross-virus overlap. (C) Integration of single-cell and bulk signatures to define the eight-gene module and assess module-associated activity. (D) Integration of infection-associated miRNAs with experimentally supported host targets and sequence-based miRNA–viral RNA predictions. (E) Functional annotation and DGIdb-based compound–gene mapping for experimental perturbation.

### 2.2 Single-cell preprocessing and quality control

Per-cell count files and GEO metadata were imported with explicit feature and count typing. Features were routed into host, viral, and spike-in classes by row-name prefix, and human gene identifiers were standardized before downstream analysis. Because plate identity and experimental condition were perfectly confounded by design, quality control was performed independently within each experimental stratum to avoid batch-induced filtering biases.

Cells were retained using an adaptive, median absolute deviation (MAD) based strategy (Lun et al., 2016). Specifically, cells were required to have a library size (total host counts) and a total number of detected genes greater than 3 MADs below their stratum median, bounded by hard minimum floors of 20,000 host counts and 2,000 detected genes, respectively. Upper-bound thresholds were applied to remove dead or dying cells: the mitochondrial read fraction was capped at 3 MADs above each stratum’s median, and the ERCC spike-in fraction was restricted to 3 MADs above the pooled median. Notably, an arbitrary upper-limit viral ceiling was not applied; heavily infected cells were retained provided they met the 20,000 host-count thresholds, ensuring robust host quantification. 2,011 of 2,260 cells (89.0%) passed QC. To ensure the hard floor of 20,000 host counts did not preferentially remove heavily infected cells due to viral-induced host shutoff, we evaluated the QC pass rate retrospectively across infection states. The survival rate was 91.5% for Unexposed cells (682/745), 92.1% for Bystander cells (302/328), and 86.5% for Infected cells (1,027/1,187). Although the QC pass rate was somewhat lower among infected cells than among unexposed or bystander cells, the majority of infected cells (86.5%) were retained for downstream analysis. Normalization used ERCC spike-in size factors computed with *scran*, followed by log transformation and selection of highly variable host genes (Lun et al., 2016; Luecken and Theis, 2019). Infection labels (Unexposed, Bystander, Infected) were dynamically assigned using the 99th percentile of viral molecules from virus-matched MOI 0 controls. The distributions of per-cell quality-control metrics, infection fractions across time and MOI, and the global structure of the retained single-cell dataset are summarized in Supplementary Figure S1.

### 2.3 Single-cell differential expression

Following quality control and normalization, downstream dimensionality reduction and clustering were performed on highly variable host genes (Luecken and Theis, 2019). To mitigate plate-level batch effects without distorting underlying biology, principal component analysis (PCA) was evaluated for batch correlation, and Harmony integration was applied prior to Shared Nearest Neighbor (SNN) graph construction and Louvain community detection (Korsunsky et al., 2019). Non-linear visualization was performed using UMAP (Luecken and Theis, 2019). Cluster-level distributions of intracellular viral load, infection-state composition, functional module scores, and clustering stability across Louvain resolutions are summarized in Supplementary Figure S2. Differential expression between infected and bystander cells was assessed using a cell-level Wilcoxon rank-sum test, performed after pooling cells by virus and experimental timepoint. This timepoint-pooled Wilcoxon analysis was used to define the virus-specific gene sets entering Stage 1 of the gene-selection workflow, using Benjamini–Hochberg FDR < 0.05 and |log2FC| ≥ 0.25. Gene expression was additionally tested against continuous intracellular viral load [log10(vRNA + 1)] using Spearman rank correlation. As an additional trajectory analysis, non-linear expression patterns across viral load were modeled using generalized additive models (GAMs) via the mgcv package (Wood, 2011). To reduce contributions from predefined technical feature classes and canonical interferon-response genes during downstream candidate selection, mitochondrial genes (MT- prefix), ribosomal protein genes (RPL/RPS prefixes), ERCC spike-ins, mock-plate responders, and canonical interferon-stimulated genes (ISGs) from a curated reference list were excluded. Mock-plate responders were defined as genes showing differential expression between unexposed control cells across plates. The filtering criteria and numbers of genes removed at each step are summarized in Supplementary Table S1. Complete virus-specific single-cell differential-expression results and gene-level associations with continuous intracellular viral RNA burden are provided in Supplementary File 1. Harmony-corrected and dimensionality-reduction embeddings were used strictly for clustering and exploratory visualization; no differential-expression conclusions were derived from batch-corrected coordinates (Korsunsky et al., 2019).

### 2.4 Bulk integration and four-tier cross-virus validation

Bulk datasets were analyzed within each dataset using matched infected-versus-control contrasts, with differential-expression thresholds and directionality harmonized before cross-dataset comparison. Cross-virus conservation was assessed using four complementary tiers. Tier 1 quantified overlap between strict differentially expressed gene sets and tested whether the observed overlap exceeded chance expectation using a one-sided hypergeometric test within the shared tested-gene universe. Because fold enrichment is influenced by DEG-set size, overlap was additionally summarized using the Jaccard index and the odds ratio derived from the corresponding 2 × 2 contingency table. Tier 2 evaluated directional concordance among overlapping differentially expressed genes. For the two neural progenitor-cell comparisons, directional agreement was evaluated using a two-sided exact binomial test against a null probability of 0.5. For the hepatic Huh7/Huh7.5 comparison, where the marginal DEG distributions were strongly skewed toward upregulation, the expected probability of directional agreement under independence was calculated from the observed marginal up- and downregulated proportions as *P*_agree_ = *P*_up,DENV_*P*_up,ZIKV_ + *P*_down,DENV_*P*_down,ZIKV_, and this comparison-specific probability was used as the binomial null. Directional agreement was additionally assessed in a threshold-free manner using a custom rank–rank hypergeometric overlap (RRHO) implementation based on a 50 × 50 rank grid (Plaisier et al., 2010). All genes in the corresponding shared tested-gene universe were ranked by a signed significance score, defined as −log10(P) × sign(log2FC), without applying the strict differential-expression threshold. At each grid position, enrichment of overlapping genes was evaluated using the hypergeometric distribution. For the cross-virus concordance analysis, RRHO was summarized using the peak −log10 hypergeometric P value within the concordant up–up quadrant, and these quadrant-specific peak values are those reported in the Results. Tier 3 quantified effect-size agreement using Spearman correlation of shrunken DESeq2 log2 fold-change estimates. Tier 4 assessed functional concordance separately for the strictly concordant upregulated and downregulated genes from each comparison using clusterProfiler enrichGO for Gene Ontology Biological Process terms and enrichKEGG for KEGG pathways, with the shared tested-gene universe for the corresponding comparison used as background and Benjamini–Hochberg correction applied to enrichment P values (Wu et al., 2021).

Throughout this manuscript, a gene was classified as strictly differentially expressed in the bulk analyses when it satisfied both adjusted P < 0.05 and |log2FC| > 1, with the fold-change threshold applied to shrunken DESeq2 estimates. These criteria were applied to the bulk contrasts reported in Supplementary Table S2 and to the applicable bulk-selection stages described in Section 2.5. The single-cell Stage 1 analysis used its separately defined criterion of FDR < 0.05 and |log2FC| ≥ 0.25. Because each cross-dataset comparison was restricted to genes detected in both datasets, the differentially expressed gene counts used in the concordance framework were calculated within the corresponding shared tested-gene universe and can therefore be lower than the per-dataset counts reported in Supplementary Table S2. Dataset-level quality-control and differential-expression diagnostics for GSE161783, GSE80434, and GSE110512 are provided in Supplementary Figures S3, S4, and S5, respectively.

### 2.5 Gene selection funnel defining the eight-gene module

The eight-gene module was defined through a sequential, fully enumerated workflow rather than by post hoc selection, with the input, criterion, and output of each step reported in Results (Table 3). The analysis was designed to identify genes commonly regulated by ZIKV and DENV across single-cell and bulk transcriptomic evidence without imposing an a priori requirement for either upregulation or downregulation.

#### Stage 1 (single-cell per-virus differential expression)

Infection-responsive gene sets were derived from the timepoint-pooled cell-level Wilcoxon rank-sum analysis comparing infected and bystander cells independently within the ZIKV and DENV datasets. Genes were retained at Benjamini–Hochberg FDR < 0.05 and |log2FC| ≥ 0.25 after artifact filtering, yielding 260 ZIKV-significant and 207 DENV-significant genes. As complementary continuous analyses, gene expression was evaluated against intracellular viral load [log10(vRNA + 1)] using Spearman correlation and generalized additive models (GAMs). Complete virus-specific single-cell differential-expression results and continuous viral-load association results are provided in Supplementary File 1.

#### Stage 2 (single-cell cross-virus intersection)

The 260 ZIKV and 207 DENV single-cell differential-expression sets were intersected, identifying 23 genes significant in both viruses. This overlap was greater than expected by chance (Fisher exact test, odds ratio 10.31, P = 3.79 × 10⁻¹⁵, calculated against a background universe of ∼19,500 genes detected across both single-cell datasets).

#### Stage 3 (directional partition of the single-cell consensus set)

The 23 shared genes were partitioned according to their regulatory direction across the two viruses into 18 co-upregulated genes (HSPA5, HERPUD1, MTHFD2, ASNS, DNAJC3, GARS1, TARS1, SELENOK, CTH, SDF2L1, DNAJB9, CHAC1, SELENOS, PSAT1, CDK2AP2, DDIT4, DDIT3, SHMT2), four co-downregulated genes (NUCKS1, DHCR24, LSM3, FGA), and one discordant gene (SLC43A1). The 18-gene co-upregulated subset, which prominently features a canonical ATF4/ISR stress-response program, was used for subsequent module-level enrichment analyses.

#### Stage 4 (bulk cross-virus directional concordance)

In the neural progenitor comparison, 856 genes met the strict differential-expression criteria concurrently in both DENV and African-lineage ZIKV contrasts, defined as adjusted P < 0.05 and |shrunken log2FC| > 1 in both viruses. Of these, 818 showed the same regulatory direction in both viruses, comprising 385 co-upregulated and 433 co-downregulated genes.

#### Stage 5 (bulk concordant core)

The 818 directionally concordant genes were further filtered using two criteria. First, a combined cross-virus effect-size score was calculated as the product of the shrunken DENV and ZIKV log2 fold changes, and genes with a product greater than the median across the 818 concordant genes were retained. Second, genes were required to occur in at least one significantly enriched Gene Ontology Biological Process or KEGG pathway (Benjamini–Hochberg adjusted P < 0.05). Application of these effect-size and pathway-membership criteria yielded a 138-gene concordant core comprising 109 co-upregulated and 29 co-downregulated genes. Gene-level differential-expression statistics and the combined cross-virus log2 fold-change product for the complete 138-gene concordant core are provided in Supplementary File 2.

#### Stage 6 (cross-study hepatic-lineage validation)

Of the 138-gene concordant core, 25 genes also met the strict differential-expression criterion (adjusted P < 0.05 and |shrunken log2FC| > 1) in the hepatic-lineage validation comparison while retaining the same regulatory direction. All 25 genes were upregulated. Because the ZIKV Huh7.5 contrast was strongly skewed toward upregulation, this stage was interpreted as cross-study hepatic-lineage replication rather than as directionally unbiased cross-tissue validation.

#### Stage 7 (final module intersection)

The 23-gene single-cell cross-virus consensus signature was intersected with the 25-gene hepatic-lineage validated bulk signature. Eight genes were present in both signatures: ASNS, CHAC1, CTH, DDIT3, DDIT4, DNAJB9, HERPUD1, and MTHFD2. All eight genes also belonged to the 18-gene co-upregulated single-cell subset defined in Stage 3. The final eight-gene module was therefore defined strictly by the intersection of the separately derived single-cell and bulk signatures; protein–protein interaction information, network centrality, miRNA evidence, and pharmacological information were not used as selection criteria.

For all subsequent analyses, the eight genes were treated as one unified module. No directional functional subgrouping was imposed, and no gene was classified as virus-beneficial or virus-restrictive because the physiological consequence of induction of an individual stress-response gene may depend on infection stage, cell type, and response magnitude (BlÃ¡zquez et al., 2014). Gene symbols were standardized to current HGNC nomenclature and cross-referenced to Entrez, Ensembl, and RefSeq identifiers. Effect sizes are reported at two analytical levels: module-level log2 fold changes computed within each infection model and log2 fold changes obtained within the cross-virus overlap analysis using its shared gene universe. The two effect-size estimates are reported separately rather than combined. Each gene was additionally assigned a primary functional annotation and a prior-evidence level describing the extent of published functional characterization in flavivirus infection; these annotations were descriptive and were not used as selection criteria.

### 2.6 Bystander control analysis

GSE161783 includes matched mock, ZIKV-exposed but uninfected bystander, and ZIKV-infected conditions in Huh7.5 cells and monocyte-derived dendritic cells (moDCs), enabling assessment of whether transcriptional responses observed in infected cells were also detectable in exposed, uninfected bystanders (Branche et al., 2022). Bystander-versus-mock and infected-versus-mock contrasts were evaluated both genome-wide and with respect to the predefined 23-gene single-cell cross-virus signature. The 23-gene signature was partitioned by regulatory direction into 18 co-upregulated genes, four co-downregulated genes, and one discordant gene. Module-level activity was quantified using the 18-gene co-upregulated subset, which had been defined from the GSE110496 single-cell analysis independently of GSE161783. Sample-level enrichment scores were calculated using gseapy.ssgsea with the default weighting parameter (alpha = 0.25) and default sample-level normalization settings. The Huh7.5 arm contained two biological replicates per condition (mock, bystander, and infected). Because of this limited replication, module-score differences in Huh7.5 cells were summarized descriptively and were not treated as definitive inferential evidence. Genome-wide infected-versus-mock and bystander-versus-mock differential-expression analyses were evaluated using the same strict bulk criterion of adjusted P < 0.05 and |shrunken log2FC| > 1. The moDC arm contained four donors, with each donor represented under mock, bystander, and infected conditions. Module-score comparisons in moDCs were therefore performed using two-sided paired t-tests to preserve the donor-matched design. Three pairwise contrasts were evaluated infected versus mock, bystander versus mock, and infected versus bystander—and the resulting P values were adjusted together using the Benjamini–Hochberg procedure. Bystander-versus-mock comparisons were used to assess whether module activity was also detectable in exposed, uninfected cells rather than to establish strict infection specificity. Because GSE161783 Huh7.5 infected-versus-mock data also contributed to Stage 6 of the final eight-gene selection workflow, analyses of this dataset were interpreted as characterization of infection-state behavior rather than as fully independent validation of the final eight-gene module.

### 2.7 Functional annotation of the unified module

Over-representation analysis of the eight-gene set was performed against Gene Ontology Biological Process, KEGG, and Reactome pathways using clusterProfiler (Wu et al., 2021), with Benjamini–Hochberg adjusted P values thresholded at 0.05 and redundant labels consolidated for presentation. The background universe for the over-representation tests consisted of all annotated human genes within the respective pathway databases. Gene Ontology and Reactome analyses used all eight genes; KEGG analysis used the seven genes with KEGG annotation, DNAJB9 being absent from that universe, and KEGG gene ratios are therefore reported over seven. Because membership in significantly enriched GO Biological Process or KEGG pathways contributed to the Stage-5 selection procedure, enrichment of the final eight-gene module is not interpreted as an independent validation of pathway involvement. Instead, these analyses provide functional annotation of the compact module and summarize the biological processes represented by its constituent genes. The complete output is reported in Supplementary File 3. To complement over-representation analysis with sample-level pathway activity, single-sample gene-set enrichment analysis (ssGSEA) was applied across the 40 bulk RNA-seq libraries for selected module-associated pathways (Fang et al., 2023), and the resulting enrichment profiles were compared across infection conditions. The resulting sample-level pathway activity profiles are shown in Figure 5D.

### 2.8 Pharmacological mapping of the module

The eight module genes were queried against the Drug–Gene Interaction Database (DGIdb, version 4.0; accessed in September 2026) to identify reported gene–compound relationships (Freshour et al., 2021). Version 4.0 was utilized to maintain consistency with the specific compound set retrieved at the time of analysis. Retrieved compounds were prioritized using a heuristic evidence score ranging from 1 to 6. This composite score was tabulated by evaluating compounds across four main criteria: (i) the strength and directionality of the reported gene–compound relationship, (ii) the mechanistic relevance of the compound to the annotated cellular function of the target gene, (iii) the clinical, regulatory, or developmental status of the compound (e.g., FDA-approved versus investigational), and (iv) the volume and quality of supporting literature available for the interaction. The score was used solely to rank compounds for experimental prioritization and should not be interpreted as a measure of binding affinity, antiviral activity, or clinical efficacy. The retrieved set included approved drugs, investigational compounds, and pathway modulators. Compounds were therefore treated as candidate tools for experimental perturbation of the eight-gene module rather than as proposed antiviral therapies. Only gene–compound relationships returned by the database query were included; no substitute compounds were assigned where a qualifying interaction was absent.

### 2.9 Construction of the infection-associated miRNA master pool

Human miRNAs reported as downregulated during ZIKV or DENV infection were compiled from previously published studies. Neither virus-specific miRNA dataset was experimentally generated in the present study. For ZIKV, we reused the literature-curated dataset previously assembled and published by (Dutta et al., 2026b), in which infection-associated miRNAs had been extracted from the published literature together with the differential-expression information reported by the respective source studies. After identifier standardization and deduplication, this resource contributed 165 ZIKV-associated downregulated miRNAs.

For DENV, an analogous literature-curation strategy was applied using (Ouyang et al., 2016; Li et al., 2024). Ouyang et al. contributed 12 downregulated miRNAs. Li et al. reported 33 downregulated miRNAs in the healthy-control versus asymptomatic-dengue comparison and 61 in the healthy-control versus acute-dengue comparison; after removing 12 miRNAs shared between these two contrasts, the Li et al. dataset contributed 82 unique miRNAs. Three miRNAs were shared between the Ouyang and Li datasets, yielding 91 unique DENV-associated downregulated miRNAs after cross-study deduplication.

For both virus contexts, differential-expression direction and associated statistical evidence were taken from the respective published source studies rather than recalculated from raw miRNA-expression data. MiRNAs were retained when the source study reported significant downregulation according to its own statistical analysis. No additional universal fold-change threshold was imposed across studies because the underlying experimental designs, biological materials, and analytical procedures differed among sources. Where available, source-reported fold differences and P values were retained in the curation records to preserve study-level provenance.

Mature miRNA identifiers and sequences were harmonized to miRBase release 22.1(Kozomara et al., 2019), and miRNAs lacking an unambiguous canonical mature sequence or a defined seed region were excluded a priori. Merging the two virus-specific collections yielded 239 unique miRNAs: 17 reported in both ZIKV and DENV contexts, 74 reported only in DENV studies, and 148 reported only in ZIKV studies. These totals are internally consistent, with 17 + 148 = 165 ZIKV-associated miRNAs and 17 + 74 = 91 DENV-associated miRNAs. The complete standardized 239-miRNA master pool, including virus-context assignment, source provenance, and available source-reported differential-expression information, is provided in Supplementary File 6.

### 2.10 Mapping miRNAs to experimentally supported host targets

The complete human miRTarBase interaction dataset was downloaded and used as the source of experimentally supported miRNA–target relationships (Cui et al., 2025). Records supported solely by computational prediction were excluded. Experimentally supported interactions derived from reporter assays, qPCR/RT-qPCR, western blotting, proteomics, CLIP-based approaches, degradome sequencing, or related experimental methods were retained. Gene identifiers were standardized to current NCBI Gene records before downstream analysis. The eight-gene host module was queried against the filtered miRTarBase dataset to identify miRNAs with experimentally supported interactions involving at least one module gene. This set was intersected with the independently constructed 239-miRNA infection-associated master pool described in Section 2.9. Virus-context assignments were retained, allowing module-targeting miRNAs to be classified as shared between ZIKV and DENV, ZIKV-specific, or DENV-specific.

Differences in the proportion of module-targeting miRNAs among the three virus-context groups were assessed using a Pearson chi-square test, followed by two-sided Fisher exact tests for pairwise comparisons. Pairwise P values were adjusted using the Benjamini–Hochberg procedure. Because the probability of identifying an experimentally supported module target may depend on how extensively an individual miRNA has been studied, research depth was quantified as the total number of experimental miRTarBase interaction records associated with each miRNA before restriction to the eight-gene module. A multivariable logistic-regression model was then fitted with module targeting (at least one experimentally supported interaction with a module gene versus none) as the binary outcome, virus-context group as a categorical predictor, and log[1 + total miRTarBase interaction records] as a covariate.

The subset of miRNAs reported in both ZIKV and DENV contexts and linked to at least one module gene was retained for shared-miRNA network analysis. For each retained miRNA–target interaction, experimental evidence was classified according to assay type. Direct physical-binding evidence comprised CLIP-based or related physical-interaction assays, including PAR-CLIP, HITS-CLIP, CLIP-seq, and CLASH, whereas functional evidence comprised expression- or protein-level readouts. Where both evidence classes were available, this was recorded accordingly. These assay-based categories were used to describe the nature of the supporting experimental evidence and were distinct from the original miRTarBase support labels. Because miRTarBase aggregates evidence across heterogeneous biological systems, these interactions were interpreted as previously experimentally supported candidate relationships rather than evidence that the corresponding regulation necessarily occurs in the specific infection models analyzed here.

### 2.11 Viral reference sequences and miRNA–viral RNA prediction

Three viral reference sequences were screened: ZIKV PRVABC59 (Asian epidemic lineage; GenBank KX377337.1), ZIKV MR766 (African prototype lineage; RefSeq NC_012532.1), and DENV-2 New Guinea C (NGC; RefSeq NC_001474.2). The two ZIKV references were selected to represent Asian and African lineages, whereas DENV-2 NGC was used as a curated serotype-2 reference. Because the infecting DENV-2 strain in the transcriptomic datasets was not necessarily identical to the reference sequence used for prediction, predicted sites were interpreted at the lineage or serotype level and should be reassessed using the exact infecting isolate before experimental testing. Partition coordinates for the viral references are provided in Supplementary File 4.

Viral RNA target-site prediction was performed using the previously established miRNAProtPred framework (Dutta et al., 2026a). For the shared-miRNA analysis, screening was restricted to the eight miRNAs reported as downregulated in both ZIKV and DENV contexts and having at least one experimentally supported interaction with the host module: hsa-miR-17-5p, hsa-miR-192-5p, hsa-miR-93-5p, hsa-let-7b-5p, hsa-miR-140-3p, hsa-miR-30e-5p, hsa-miR-361-3p, and hsa-miR-548ag. The CDS and 3′UTR partitions of each viral reference were screened using the previously described strict and relaxed search modes. Strict mode required exact Watson–Crick seed complementarity, whereas relaxed mode used the hierarchical exact-first procedure and permitted a single G:U wobble according to the miRNAProtPred framework. Duplex minimum free energy (MFE) was evaluated using ViennaRNA RNAduplex.

MFE was retained as a prioritization metric rather than a hard inclusion criterion. Predicted sites were categorized according to the previously defined miRNAProtPred energy classes as extremely strong (MFE ≤ −15 kcal/mol), strong (> −15 to ≤ −12 kcal/mol), moderate (> −12 to ≤ −10 kcal/mol), or weak (> −10 kcal/mol). Predictions were summarized at both the individual-site level and the miRNA–genome-pair level because a single miRNA–genome combination could contain multiple retained sites. The analysis focused on CDS and 3′UTR regions; the 5′UTR was not screened. Predictions were not filtered for cross-isolate conservation or target-site structural accessibility and were therefore interpreted as sequence-compatibility candidates for experimental investigation rather than evidence of intracellular binding, viral repression, or antiviral activity.

### 2.12 Reciprocal cross-virus miRNA screening

Virus-specific miRNAs were screened against the reciprocal virus using the same analytical sequence in both directions. Candidates were required to have experimentally supported targeting of at least one of the eight module genes and at least one retained predicted interaction with the reciprocal viral genome. In the DENV-to-ZIKV direction, predictions were evaluated across the CDS and 3′UTR partitions of both ZIKV references, whereas in the ZIKV-to-DENV direction they were evaluated across the CDS and 3′UTR partitions of DENV-2 NGC. Candidates with retained predictions in both CDS and 3′UTR were designated as having dual-region coverage. Dual-region coverage was treated as a descriptive feature and was not required for candidate inclusion.

Targeted literature contextualization was performed for all candidates passing the host-target and reciprocal viral-RNA prediction steps. For each human miRNA, prior ZIKV- and DENV-related evidence was recorded based on the available literature. Literature status was used only to provide biological context and was not used as an inclusion or exclusion criterion, nor as a measure of biological validity. Candidates without an identified prior report were described as having no relevant human flavivirus literature identified rather than as definitively novel. Detailed literature assignments and supporting references are provided in Supplementary Table S9.

### 2.13 Network visualization, software, and reproducibility

Protein–protein interaction relationships among the eight module genes were retrieved from the STRING REST API for Homo sapiens (taxonomy ID 9606) using a required interaction score of 400, with the network restricted to the predefined eight module genes and no first- or second-shell expansion. Network files integrating STRING-derived PPI relationships, experimentally supported miRNA–host-gene interactions, and computationally predicted miRNA–viral RNA interactions were generated in Python and visualized in Cytoscape v3.10.4 (Shannon et al., 2003). R-based analyses were performed in R v4.6.0. The verified R environment included SingleCellExperiment v1.34.0, scater v1.40.2, scran v1.40.0, Seurat v5.5.1, edgeR v4.10.5, limma v3.68.5, DESeq2 v1.52.0, clusterProfiler v4.20.0, fgsea v1.38.0, igraph v2.3.3, pheatmap v1.0.13, and org.Hs.eg.db v3.23.1. Python-based analyses were performed in Python v3.12.3 using pandas v3.0.5, NumPy v1.26.4, SciPy v1.11.4, matplotlib v3.6.3, seaborn v0.13.2, and Biopython v1.88. ssGSEA was performed with gseapy, and viral-sequence processing and miRNA–viral RNA prediction used the miRNAProtPred workflow described in Section 2.11. Bulk RNA-seq preprocessing additionally used HISAT2 and featureCounts from the Subread package. Complete software and package versions are provided in Supplementary File 5.

## 3 Results

### 3.1 Per-dataset differential expression spans a wide amplitude range

The six primary infection contrasts differed by more than an order of magnitude in the number of genes meeting the strict differential-expression criterion of adjusted P < 0.05 and |shrunken log2FC| > 1. DENV-2 infection in human neural progenitor cells produced the broadest response, with 6,353 strict differentially expressed genes, comprising 3,251 upregulated and 3,102 downregulated genes. African-lineage ZIKV infection in the same cell type produced 1,469 strict genes, comprising 627 upregulated and 842 downregulated genes, whereas Asian-lineage ZIKV produced the smallest response, with 131 strict genes (99 upregulated and 32 downregulated). In hepatic models, DENV-2 infection in Huh7 cells produced 816 strict genes (613 upregulated and 203 downregulated), whereas ZIKV infection in Huh7.5 cells produced 162 strict genes (160 upregulated and 2 downregulated). In monocyte-derived dendritic cells (moDCs), ZIKV infection produced 1,245 strict differentially expressed genes, comprising 747 upregulated and 498 downregulated genes. Complete differential-expression statistics for all six contrasts are provided in Supplementary Table S2.

### 3.2 Cross-virus transcriptional concordance is observed across neural and hepatic-lineage comparisons

Despite substantial differences in response amplitude, significant cross-virus transcriptional overlap was observed across all three comparisons summarized in Table 2. In human neural progenitor cells, DENV-2 and African-lineage ZIKV (MR766) shared 856 strictly differentially expressed genes within a shared tested-gene universe of 20,791 genes, compared with 386.6 expected under the hypergeometric null (2.21-fold enrichment). Of these 856 overlapping genes, 818 showed the same regulatory direction and 38 were discordant, corresponding to 95.56% directional agreement. Threshold-free RRHO analysis also identified strong concordant upregulated enrichment, with an up–up quadrant peak of −log10(P) = 97.0. Across all genes in the shared tested-gene universe, shrunken log2 fold-change estimates were positively correlated between the two infections (Spearman ρ = 0.4488).

**Table 2.** Quantitative cross-virus transcriptional concordance across three comparisons.

| **Comparison** | **Shared tested-gene universe** | **DEG set 1** | **DEG set 2** | **Expected overlap** | **Observed overlap** | **Fold enrichment** | **Hypergeometric P** | **Jaccard index** | **Odds ratio** | **Concordant** | **Discordant** | **Directional agreement** | **Binomial null** | **Binomial P** | **Spearman ρ** |
|---|---|---|---|---|---|---|---|---|---|---|---|---|---|---|---|
| DENV-2 vs ZIKV-M, hNPC | 20,791 | 5,757 | 1,396 | 386.55 | 856 | 2.21 | 1.20 × 10<sup>−163</sup> | 0.1359 | 4.69 | 818 | 38 | 95.56% | 0.5 | 9.85 × 10<sup>−192</sup> | 0.4488 |
| DENV-2 vs ZIKV-C, hNPC | 17,633 | 4,523 | 130 | 33.35 | 111 | 3.33 | 1.20 × 10<sup>−46</sup> | 0.0244 | 17.33 | 108 | 3 | 97.30% | 0.5 | 1.76 × 10<sup>−28</sup> | 0.5385 |
| **DENV Huh7 vs ZIKV Huh7.5, hepatic-lineage cross-study** | 13,869 | 639 | 152 | 7.00 | 100 | 14.28 | 1.97 × 10<sup>−97</sup> | 0.1447 | 47.02 | 100 | 0 | 100% | **0.7476** | **4.40 × 10<sup>−13</sup>** | 0.6405 |

Strict DEGs were defined by adjusted P < 0.05 and \|shrunken log2FC\| > 1. Hypergeometric P values test whether DEG overlap exceeds chance expectation within the corresponding shared tested-gene universe. Jaccard indices and overlap odds ratios were calculated from the corresponding DEG-overlap contingency tables. For the two hNPC comparisons, directional agreement was evaluated using two-sided exact binomial tests against a null probability of 0.5. For the Huh7/Huh7.5 hepatic-lineage comparison, the expected probability of directional agreement under independence was calculated from the observed marginal up- and downregulated DEG proportions, yielding P\_agree = 0.7476; this comparison-specific probability was used as the binomial null. Spearman ρ was calculated across the full shared tested-gene universe using shrunken DESeq2 log2 fold-change estimates.

The Asian-lineage ZIKV comparison showed a substantially smaller transcriptional response. Within the corresponding shared tested-gene universe of 17,633 genes, 4,523 genes were strictly differentially expressed following DENV-2 infection compared with 130 following ZIKV FSS13025 infection. Nevertheless, 111 genes overlapped between the two strict DEG sets, compared with 33.3 expected under the hypergeometric null (3.33-fold enrichment), and 108 of the 111 overlapping genes showed concordant directionality (97.30%). Effect sizes across the shared tested-gene universe remained positively correlated (Spearman ρ = 0.5385), and RRHO identified a concordant up–up peak of −log10(P) = 85.5.

In the cross-study hepatic-lineage comparison, DENV-2-infected Huh7 cells and ZIKV-infected Huh7.5 cells shared 100 strictly differentially expressed genes within a shared tested-gene universe of 13,869 genes, compared with approximately 7.0 expected under the hypergeometric null (14.28-fold enrichment). All 100 overlapping genes showed the same regulatory direction, and effect sizes were positively correlated across the shared tested-gene universe (Spearman ρ = 0.6405). Because the marginal DEG distributions were strongly skewed toward upregulation in both contrasts (482 of 639 DENV DEGs and 150 of 152 ZIKV DEGs were upregulated), the standard 0.5 directional-agreement null was not appropriate. An imbalance-aware null derived from the observed marginal up- and downregulated proportions gave an expected agreement probability of 0.7476; the observed 100 of 100 concordant genes remained significantly greater than expected under this corrected null (two-sided exact binomial P ≈ 4.40 × 10⁻¹³). RRHO likewise identified concordant upregulated enrichment, with an up–up quadrant peak of −log10(P) = 120.8.

Because fold enrichment is affected by DEG-set size, overlap was additionally summarized using Jaccard indices and odds ratios. The DENV/ZIKV-M, DENV/ZIKV-C, and hepatic-lineage comparisons yielded Jaccard indices of 0.1359, 0.0244, and 0.1447, respectively, with corresponding odds ratios of 4.69, 17.33, and 47.02. These complementary measures were used to compare overlap patterns without interpreting fold enrichment alone as a ranking of concordance strength.

Inspection of the GSE80434 metadata confirmed that the DENV-2 and ZIKV contrasts used separate mock-control groups: the DENV contrast used three dedicated DENV-mock libraries, whereas the ZIKV contrasts used four separate mock libraries. Thus, the neural cross-virus effect estimates did not share a common mock denominator. Because Huh7.5 is derived from the Huh7 lineage, the hepatic comparison is interpreted as cross-study hepatic-lineage replication rather than independent cross-tissue validation. Cross-virus overlap patterns are summarized in Figure 2.

**Figure 2.**
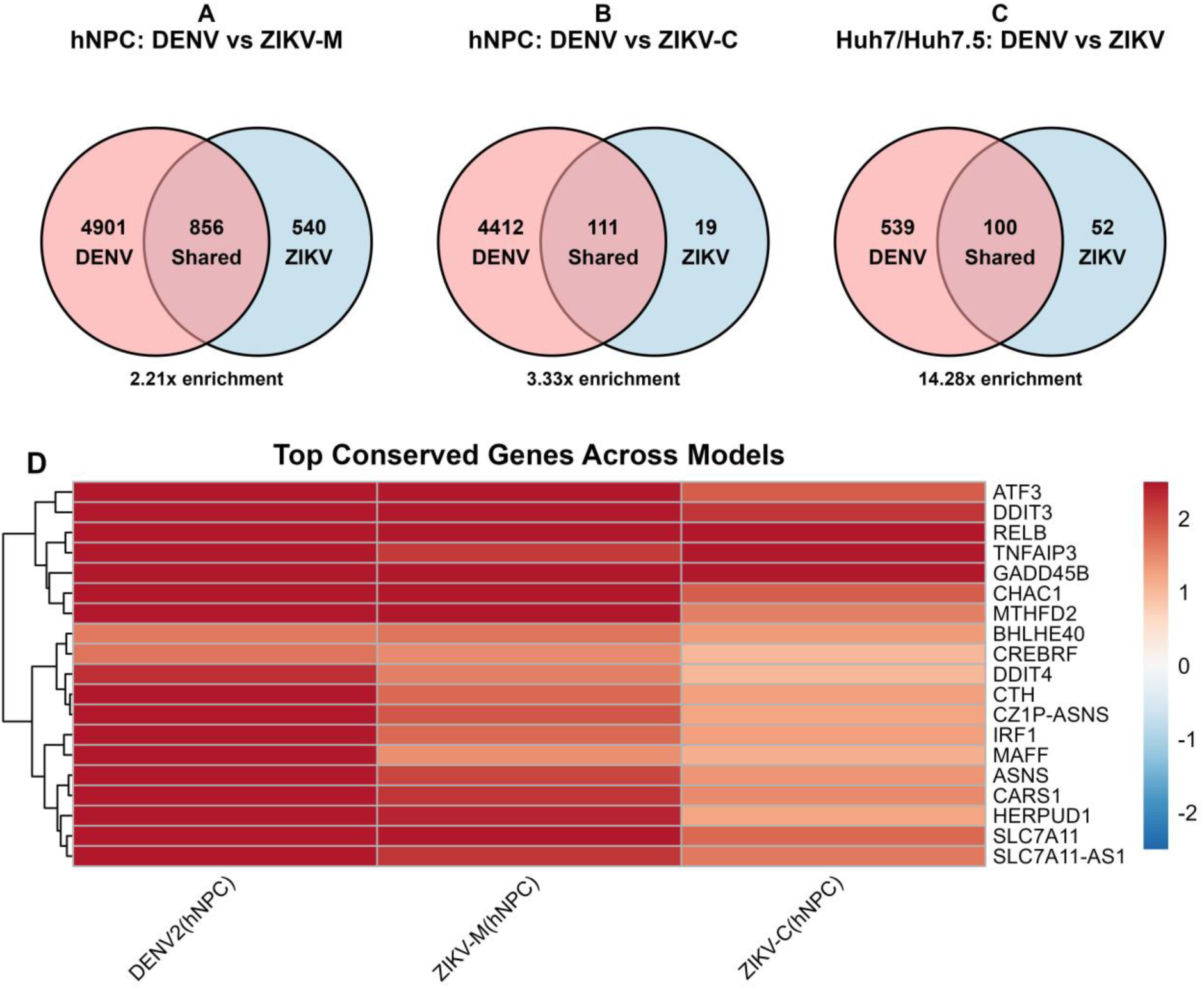
Cross-virus transcriptomic concordance across ZIKV and DENV infection models. (A–C) Overlap of strict differentially expressed genes between DENV-2 and ZIKV within comparison-specific shared gene universes, showing 2.21-fold enrichment for DENV/ZIKV-M in hNPCs, 3.33-fold for DENV/ZIKV-C in hNPCs, and 14.28-fold for the Huh7/Huh7.5 hepatic-lineage comparison. (D) Heatmap of selected concordantly regulated genes across the three hNPC infection contrasts.

### 3.3 A documented funnel reduces the transcriptome to an eight-gene module

The path from genome-wide data to the eight-gene module is enumerated in Table 3 so that each reduction step can be reconstructed. At single-cell resolution, the timepoint-pooled Wilcoxon analysis identified 260 ZIKV-significant and 207 DENV-significant genes, of which 237 were ZIKV-only, 184 were DENV-only, and 23 were shared. The shared set was significantly enriched over chance expectation (Fisher exact test, odds ratio = 10.31, P = 3.79 × 10⁻¹⁵).

**Table 3.** Gene selection funnel. Each stage lists its input, the criterion applied and the resulting output count.

| **Stage** | **Input** | **Criterion applied** | **Output** |
|---|---|---|---|
| 1. Single-cell per-virus differential expression | Single-cell transcriptome | Timepoint-pooled Wilcoxon rank-sum test, infected vs bystander; FDR < 0.05 and \|log2FC\| ≥ 0.25 after artifact filtering | 260 ZIKV, 207 DENV |
| 2. Single-cell cross-virus intersection | 260 ZIKV ∩ 207 DENV | Significant in both viruses (Fisher OR 10.31, P = 3.79 × 10<sup>−15</sup>) | 23 genes |
| 3. Single-cell directional partition | 23 shared genes | Partition by regulatory direction | 18 up, 4 down, 1 discordant |
| 4. Bulk directional concordance | 856 overlapping hNPC genes | Same regulatory direction in both viruses | 818 genes (385 up, 433 down) |
| 5. Bulk concordant core | 818 concordant genes | Cross-virus shrunken-log2FC product > median across the 818 concordant genes AND membership in ≥1 significant GO:BP or KEGG pathway (BH-adjusted P < 0.05) | 138 (109 up, 29 down) |
| 6. Cross-study hepatic-lineage validation | 138 concordant genes | Adjusted P < 0.05 and \|shrunken log2FC\| > 1, with the same regulatory direction in the hepatic-lineage comparison | 25 genes (all up) |
| 7. Final module intersection | 23 single-cell ∩ 25 hepatic-lineage validated | Present in both signatures | 8 module genes |

In the bulk neural progenitor comparison, 856 genes met the strict differential-expression criteria concurrently in both DENV and African-lineage ZIKV contrasts (adjusted P < 0.05 and |shrunken log2FC| > 1). Of these, 818 showed the same regulatory direction in both viruses, comprising 385 co-upregulated and 433 co-downregulated genes. The 818 concordant genes were then filtered using the predefined Stage-5 criteria: the product of the shrunken DENV and ZIKV log2 fold changes was required to exceed the median across the concordant set, and genes were additionally required to occur in at least one significantly enriched Gene Ontology Biological Process or KEGG pathway (Benjamini–Hochberg adjusted P < 0.05). These criteria yielded a 138-gene concordant core comprising 109 co-upregulated and 29 co-downregulated genes.

Of the 138-gene concordant core, 25 genes also met the strict differential-expression criterion in the cross-study hepatic-lineage comparison while retaining the same regulatory direction. All 25 genes were upregulated. Because the ZIKV Huh7.5 contrast was strongly skewed toward upregulation, this stage is interpreted as hepatic-lineage replication rather than as directionally unbiased validation across distinct tissue contexts.

The resulting 25-gene hepatic-lineage validated signature was intersected with the 23-gene single-cell cross-virus consensus signature. Eight genes were present in both signatures: ASNS, CHAC1, CTH, DDIT3, DDIT4, DNAJB9, HERPUD1, and MTHFD2. All eight also belonged to the 18-gene co-upregulated single-cell subset. The final eight-gene module was therefore defined by the sequential transcriptomic selection workflow and did not incorporate protein–protein interaction centrality, miRNA evidence, or pharmacological information as selection criteria. The single-cell cross-virus overlap and expression profiles of the resulting module are summarized in Figure 3. Additional cluster-level analyses, including intracellular viral burden, infection-state composition, functional module scores, and clustering stability across Louvain resolutions, are shown in Supplementary Figure S2. Protein–protein interaction relationships among the eight module genes were visualized for biological context only and did not contribute to module selection or ranking (Supplementary Figure S6).

**Figure 3.**
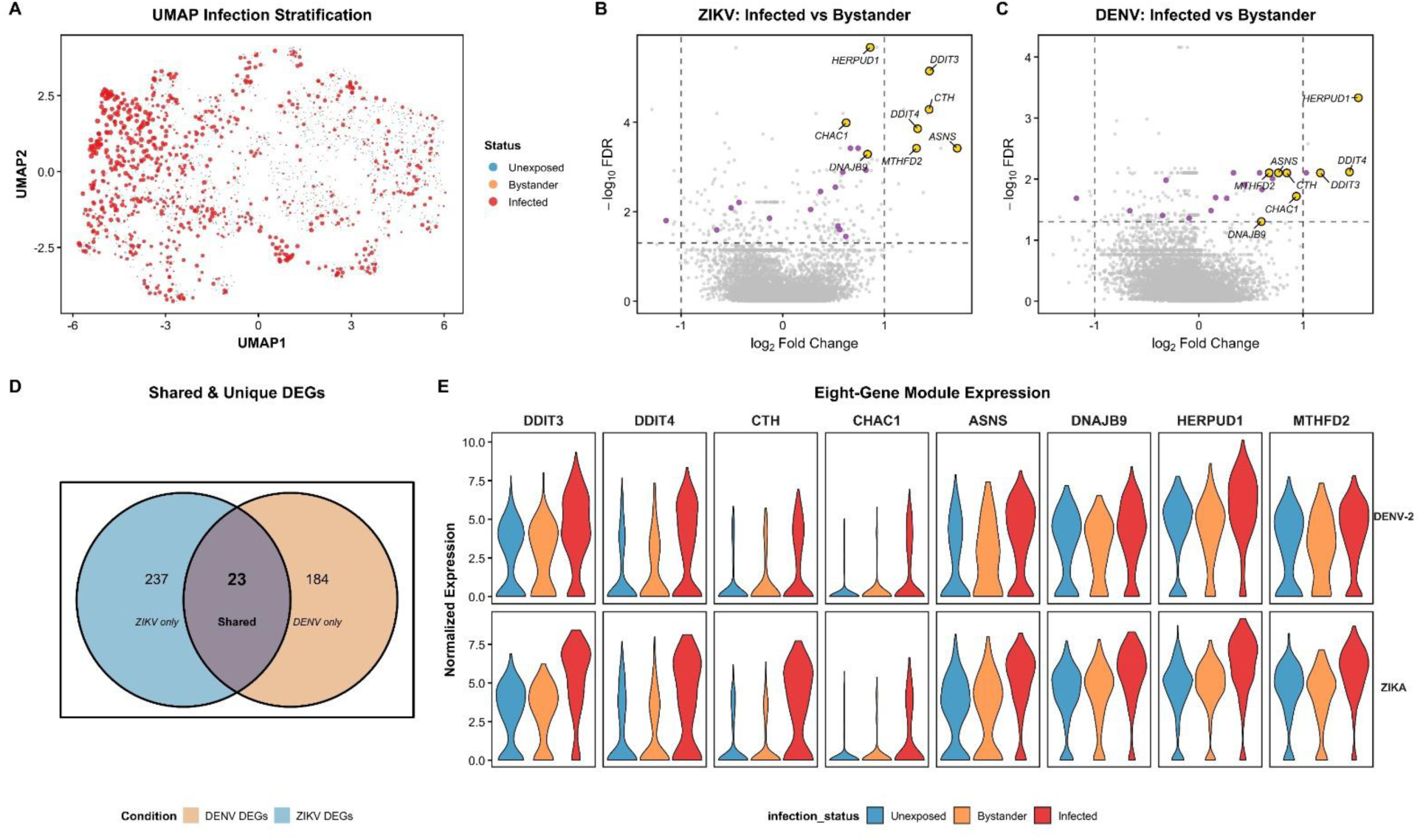
Single-cell analysis identifies a shared ZIKV–DENV transcriptional signature and visualizes the final eight-gene module. (A) UMAP of single cells classified as unexposed, bystander, or infected according to intracellular viral RNA. (B,C) Volcano plots of infected-versus-bystander differential expression for ZIKV and DENV, with the eight final module genes highlighted. All eight belong to the 23-gene single-cell intersection shown in panel D and were subsequently retained through bulk hepatic-lineage validation. (D) Overlap of ZIKV- and DENV-associated differentially expressed genes, identifying 23 genes shared between both infections. (E) Normalized expression of the eight module genes across unexposed, bystander, and infected cells in the ZIKV and DENV contexts.

The 25 hepatic-lineage validated genes were HERPUD1, DNAJB9, ASNS, CTH, CHAC1, DDIT4, MTHFD2, DDIT3, TRIB3, SLC7A11, GADD45B, NIBAN1, ATF3, BBC3, MAFF, TNFAIP3, RELB, TSPYL2, CARS1, ALDH1L2, SESN2, ADM2, STC2, INHBE, and IRF1. Functional enrichment associated with the Stage-5 filtering step highlighted ER-stress response, unfolded-protein-response, and integrated-stress-response processes among the co-upregulated genes, with KEGG additionally identifying one-carbon metabolism by folate and amino-acid biosynthesis. The 29 co-downregulated genes were associated with gliogenesis and glial differentiation, including contributions from OLIG1, PLP1, HES5, and GPR17. No co-downregulated genes passed the subsequent hepatic-lineage validation stage; consequently, the final eight-gene module was composed entirely of co-upregulated genes.

### 3.4 All eight genes are significantly induced in both viruses

Virus-specific single-cell differential-expression estimates for the eight module genes are summarized in Table 4. All eight genes were significantly upregulated in both the ZIKV and DENV analyses of GSE110496 and therefore belonged to the co-upregulated subset of the 23-gene single-cell cross-virus consensus signature. In the ZIKV analysis, average log2 fold changes ranged from +1.624 for MTHFD2 to +3.325 for DDIT3, with Benjamini–Hochberg-adjusted P values ranging from 2.0 × 10⁻⁶ to 5.18 × 10⁻⁴. In the DENV analysis, average log2 fold changes ranged from +2.310 for DNAJB9 to +4.591 for HERPUD1, with adjusted P values ranging from 0.00047 to 0.04980.

**Table 4.** Virus-specific single-cell differential expression of the eight-gene module. Average log2 fold-change (avg_log2FC) estimates and Benjamini–Hochberg-adjusted P values were obtained from the primary GSE110496 single-cell differential-expression analyses comparing infected and bystander cells separately for ZIKV and DENV. All eight genes were significant in both virus-specific analyses and belonged to the 18-gene co-upregulated subset of the single-cell cross-virus consensus signature. The cross-virus intersection did not involve recalculation of effect sizes; therefore, the values shown are the original virus-specific differential-expression estimates.

| **Gene** | **ZIKV single-cell avg_log2FC** | **ZIKV adjusted P** | **DENV single-cell avg_log2FC** | **DENV adjusted P** |
|---|---|---|---|---|
| **DDIT3** | +3.325 | 7.0 × 10<sup>−6</sup> | +3.411 | 0.00792 |
| **DDIT4** | +2.947 | 1.40 × 10<sup>−4</sup> | +4.178 | 0.00766 |
| **CTH** | +2.721 | 5.2 × 10<sup>−5</sup> | +2.854 | 0.00792 |
| **CHAC1** | +2.237 | 1.03 × 10<sup>−4</sup> | +2.628 | 0.01916 |
| **ASNS** | +2.202 | 3.82 × 10<sup>−4</sup> | +2.952 | 0.00792 |
| **DNAJB9** | +2.083 | 5.18 × 10<sup>−4</sup> | +2.310 | 0.04980 |
| **HERPUD1** | +1.992 | 2.0 × 10<sup>−6</sup> | +4.591 | 0.00047 |
| **MTHFD2** | +1.624 | 3.82 × 10<sup>−4</sup> | +2.841 | 0.00792 |

These estimates were obtained from the primary virus-specific single-cell differential-expression analyses comparing infected and bystander cells. The subsequent cross-virus intersection identified genes significant in both virus contexts but did not recalculate their effect sizes; therefore, a single original virus-specific avg_log2FC estimate is reported for each gene and virus. All eight genes subsequently satisfied the bulk-selection and hepatic-lineage validation criteria described in Section 2.5 and were retained in the final cross-virus module.

### 3.5 The 18-gene co-upregulated signature shows context-dependent activity in infected and bystander cells

The matched mock, ZIKV-exposed but uninfected bystander, and ZIKV-infected arms of GSE161783 were used to assess how the 18-gene co-upregulated single-cell signature behaved across infection states. The complete 23-gene single-cell consensus set, its partition into 18 co-upregulated, four co-downregulated, and one discordant gene, and membership in the final eight-gene module are provided in Supplementary Table S3. Dataset-level diagnostic analyses for GSE161783, including principal-component structure, sample-to-sample distances, differential-expression profiles, and expression patterns of the most variable differentially expressed genes, are provided in Supplementary Figure S3.

In Huh7.5 cells, mean module enrichment scores increased from 0.930 in mock cells to 0.969 in bystander cells and 1.417 in directly infected cells. Because this arm contained only two biological replicates per condition, these differences were interpreted descriptively rather than as definitive inferential evidence. At the gene level, 10 of the 18 signature genes met the strict differential-expression criterion in infected-versus-mock Huh7.5 cells, whereas no strict differentially expressed genes were detected genome-wide in the bystander-versus-mock contrast. The limited replication, however, does not support a conclusion that module activation was specific to directly infected cells or absent from bystander cells.

In monocyte-derived dendritic cells, mean module enrichment scores were 0.162 in mock cells, 0.189 in bystander cells, and 0.209 in directly infected cells. In donor-matched paired analyses, the infected-versus-mock comparison showed a modest but significant increase after Benjamini–Hochberg correction (FDR = 0.017), whereas bystander-versus-mock and infected-versus-bystander comparisons were not significant (both FDR = 0.348). Despite the limited module-level separation, both infected and bystander moDCs underwent substantial transcriptional remodeling: 1,245 genes met the strict differential-expression criterion in infected-versus-mock cells, compared with 3,087 in bystander-versus-mock cells. Within the 18-gene signature, only PSAT1 met the strict criterion in infected moDCs, whereas MTHFD2 and PSAT1 met the criterion in bystander cells.

Together, these results indicate that the 18-gene signature is context dependent and should not be interpreted as a universal marker of direct infection. Huh7.5 cells showed a descriptively larger module score in infected cells, but the small sample size precluded strong inference regarding infected-versus-bystander separation. In moDCs, direct infection produced only modest coordinated module-level activity, while the extensive bystander transcriptional response showed that exposure to the infected-cell environment can induce substantial host remodeling without strong activation of this particular signature. The corresponding module-level, gene-level, and genome-wide responses are summarized in Figure 4 and Supplementary Table S4.

**Figure 4.**
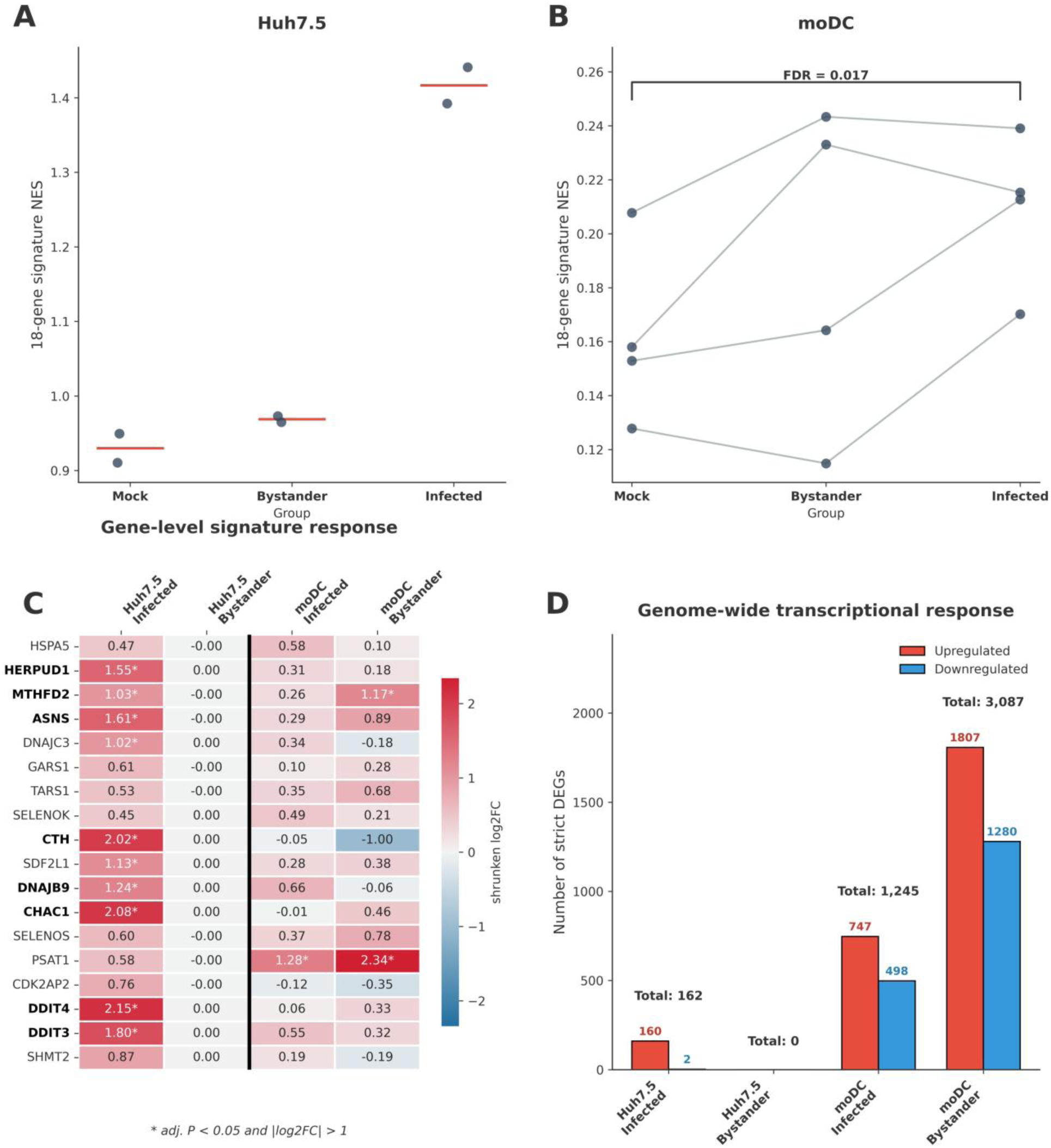
Context-dependent activity of the 18-gene co-upregulated single-cell signature in infected and bystander cells. (A) ssGSEA normalized enrichment scores for the 18-gene signature in Huh7.5 cells; red lines indicate group means. With only two biological replicates per condition, differences were interpreted descriptively. (B) Donor-matched module scores in moDCs. Infected versus mock was significant after Benjamini–Hochberg correction (FDR = 0.017), whereas bystander versus mock and infected versus bystander were not significant (both FDR = 0.348). (C) Shrunken log2 fold changes for the 18 signature genes relative to mock controls. Bold labels denote the eight final module genes; asterisks indicate adjusted P < 0.05 and |shrunken log2FC| > 1. (D) Genome-wide numbers of strict differentially expressed genes across the corresponding GSE161783 contrasts.

### 3.6 The module concentrates ER, ISR, metabolic, and redox functions

Over-representation analysis of the final eight-gene module identified 126 Gene Ontology (GO) Biological Process terms, four KEGG pathways, and 20 Reactome pathways at a Benjamini–Hochberg-adjusted P-value threshold of 0.05 (Figure 5A–C; Supplementary Table S5; Supplementary File 3). The enriched annotations converged on endoplasmic-reticulum (ER) stress, integrated stress-response biology, amino-acid and one-carbon metabolism, redox homeostasis, and apoptosis. Among the strongest GO signals, response to unfolded protein and response to topologically incorrect protein each included five of the eight module genes, with approximately 81-fold and 73-fold enrichment, respectively (adjusted P = 2.79 × 10⁻⁷). ER unfolded-protein-response terms and intrinsic apoptotic signaling in response to ER stress were also strongly enriched, linking DDIT3, HERPUD1, DNAJB9, CHAC1, and other module components to proteostatic and stress-associated processes (Figure 5A).

**Figure 5.**
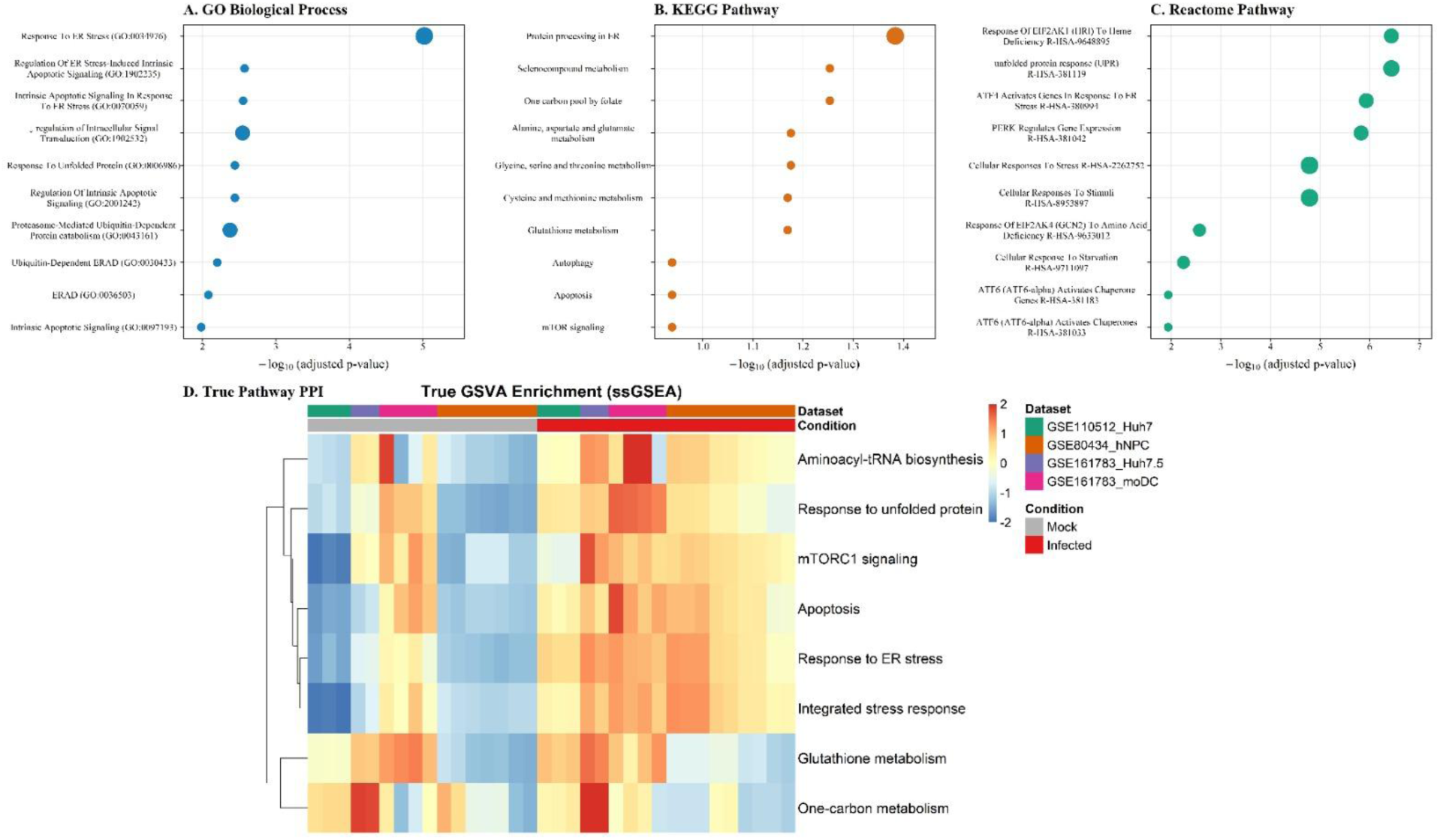
Functional annotation and sample-level pathway activity associated with the eight-gene module. (A–C) Enriched Gene Ontology Biological Process, KEGG, and Reactome terms associated with the module, highlighting ER stress, unfolded-protein response, integrated stress response, amino-acid and one-carbon metabolism, redox-related processes, and apoptosis. Significance is shown as −log10 Benjamini–Hochberg-adjusted P values. (D) ssGSEA profiles of selected stress- and metabolism-associated pathways across bulk RNA-seq samples, with dataset and condition annotations shown above the heatmap. Complete over-representation results are provided in Supplementary File 3.

KEGG analysis identified four significant pathways: integrated stress response (ISR) signaling (hsa04156; adjusted P = 3.51 × 10⁻⁴), one-carbon pool by folate (hsa00670; adjusted P = 0.00415), biosynthesis of amino acids (hsa01230; adjusted P = 0.0102), and protein processing in the endoplasmic reticulum (hsa04141; adjusted P = 0.0406) (Figure 5B). The ISR pathway involved DDIT3, DDIT4, and CHAC1, whereas the metabolic annotations reflected contributions from genes including MTHFD2, CTH, and ASNS. Only seven of the eight module genes were represented in the KEGG annotation universe because DNAJB9 lacked a corresponding KEGG annotation; KEGG gene ratios were therefore calculated over seven genes.

Reactome analysis further resolved several branches of the cellular stress response (Figure 5C). These included the response of EIF2AK1/HRI to heme deficiency, ATF4-dependent transcription during ER stress, the unfolded protein response, PERK-regulated gene expression, and the EIF2AK4/GCN2 response to amino-acid deficiency. The HRI response to heme deficiency showed approximately 282-fold enrichment and was among the strongest multi-gene Reactome annotations, while ATF4-dependent ER-stress transcription showed approximately 265-fold enrichment. Additional Reactome terms linked individual module genes to cysteine and homocysteine metabolism, glutathione metabolism, folate metabolism, and ER chaperone responses. The enrichment was not distributed uniformly across all eight genes. Several ER-stress annotations were supported by overlapping subsets of genes, whereas some metabolic terms were represented by individual module components. Consequently, very high fold-enrichment values for small pathways reflect narrow annotation backgrounds rather than broad participation of all eight genes. Because membership in significantly enriched GO Biological Process or KEGG pathways contributed to the Stage-5 gene-selection procedure, over-representation analysis of the final eight-gene set was interpreted as functional annotation rather than as independent validation of pathway involvement.

To complement the over-representation analysis with sample-level information, ssGSEA was evaluated across the bulk transcriptomic samples (Figure 5D). The resulting profiles visualized variation in module-associated processes including aminoacyl-tRNA biosynthesis, unfolded-protein response, mTORC1 signaling, apoptosis, ER-stress response, integrated stress response, glutathione metabolism, and one-carbon metabolism across datasets and infection conditions. Together, the enrichment and ssGSEA analyses place the eight-gene module within a connected stress–metabolic framework while also showing that pathway activity varies across experimental contexts.

### 3.7 A 239-miRNA evidence base converges on the module

Integration of the published ZIKV resource with the curated DENV set yielded 239 unique downregulated miRNAs after identifier standardization: 17 were reported in both virus contexts, 74 were DENV-specific, and 148 were ZIKV-specific (Figure 6A; Supplementary File 6). Of the 239 miRNAs, 237 (99.2%) carried at least one experimentally supported target record, spanning 15,065 unique host genes across 129,031 unique miRNA–gene pairs. The complete experimentally supported miRNA–target interaction mapping is provided in Supplementary File 7.

**Figure 6.**
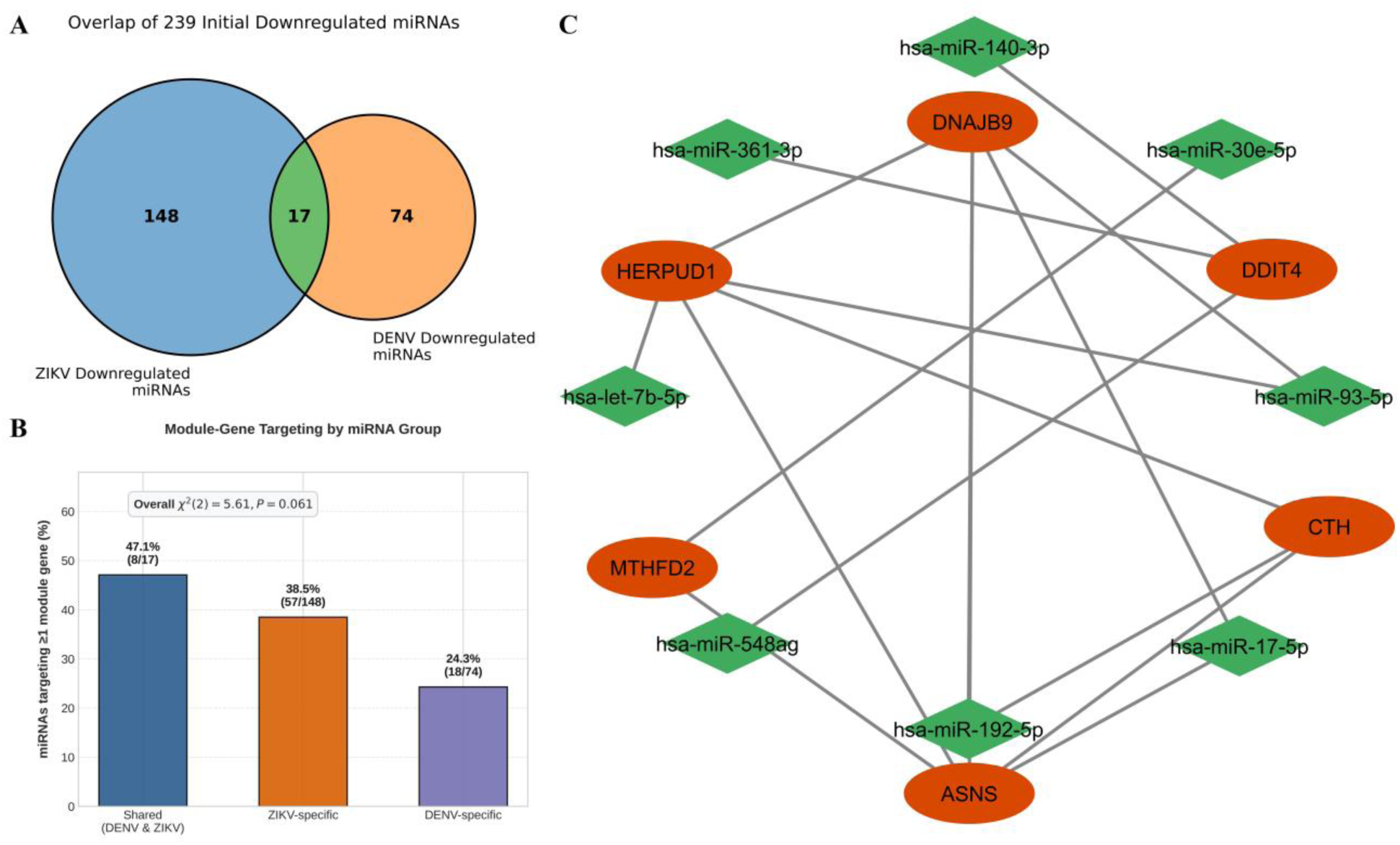
Integration of infection-associated miRNAs with the eight-gene host module. (A) Overlap of 239 downregulated infection-associated miRNAs, comprising 148 ZIKV-specific, 74 DENV-specific, and 17 shared miRNAs. (B) Proportion of miRNAs in each group with at least one experimentally supported interaction involving a module gene: 8/17 shared (47.1%), 57/148 ZIKV-specific (38.5%), and 18/74 DENV-specific (24.3%); overall χ²(2) = 5.61, P = 0.061. (C) Experimentally supported network connecting the eight shared module-targeting miRNAs to six module genes through 11 unique miRNA–gene interactions. Green diamonds denote miRNAs, orange ovals denote module genes, and edges represent experimentally supported interactions.

Filtering these experimentally supported interactions against the eight-gene module identified 8 of 17 shared miRNAs (47.1%), 57 of 148 ZIKV-specific miRNAs (38.5%), and 18 of 74 DENV-specific miRNAs (24.3%) with at least one supported interaction involving a module gene (Figure 6B). Although the observed targeting proportion was numerically highest among miRNAs reported in both virus contexts, the overall difference among the three groups did not reach conventional statistical significance (χ²(2) = 5.61, P = 0.0605). Pairwise two-sided Fisher exact tests likewise did not provide robust evidence of group differences after correction for multiple comparisons.

Because miRNAs reported in both ZIKV and DENV studies may also be more extensively represented in the experimental literature, we evaluated whether research depth influenced the probability of identifying a module-gene interaction. Shared miRNAs showed greater representation in miRTarBase, with a median of 1,055 experimentally supported interaction records per miRNA compared with 592.5 among DENV-specific miRNAs. In a multivariable logistic-regression model incorporating log-transformed miRTarBase record count, research depth was strongly associated with identification of at least one module-gene interaction (P < 0.0001). After adjustment for research depth, the difference in module-targeting frequency between shared and DENV-specific miRNAs was not statistically significant (P = 0.150). Thus, the higher unadjusted targeting proportion among shared miRNAs should be interpreted cautiously because it is at least partly associated with their greater representation in the existing experimental literature.

### 3.8 Eight shared miRNAs collectively target six of the eight module genes

Eight miRNAs reported as downregulated in both ZIKV and DENV contexts had experimentally supported interactions with at least one member of the eight-gene module. Together, these miRNAs contributed 11 unique miRNA–target interactions covering six of the eight module genes (Supplementary Table S6; Figure 6C). No individual miRNA targeted more than two module genes. The broadest regulators—hsa-miR-17-5p, hsa-miR-192-5p, and hsa-miR-93-5p—each targeted two genes, indicating that module coverage is a collective property of the shared-miRNA ensemble rather than of a single dominant regulator. Targeting was unevenly distributed across the six covered genes. DNAJB9 and DDIT4 showed the greatest regulatory redundancy, each being targeted by three shared miRNAs. DNAJB9 was targeted by hsa-miR-17-5p, hsa-miR-192-5p, and hsa-miR-93-5p, whereas DDIT4 was targeted by hsa-miR-140-3p, hsa-miR-361-3p, and hsa-miR-548ag. HERPUD1 was targeted by two miRNAs, hsa-let-7b-5p and hsa-miR-93-5p. ASNS, CTH, and MTHFD2 were each targeted by a single shared miRNA: hsa-miR-17-5p, hsa-miR-192-5p, and hsa-miR-30e-5p, respectively. No experimentally supported interaction with the shared-miRNA pool was identified for CHAC1 or DDIT3. This interaction architecture is visualized in Figure 6C.

All eight shared module-targeting miRNAs were reported as downregulated in both infection contexts, whereas the eight module genes were induced in the transcriptomic analyses. This provides cross-study directional consistency with a potential post-transcriptional de-repression model. Because the miRNA and mRNA measurements originated from independent studies and were not paired, no within-sample correlation, causal relationship, or magnitude of de-repression was inferred. The 11 miRNA–target interactions were supported by experimentally derived evidence in miRTarBase. Nine interactions were supported by direct physical-binding approaches, including PAR-CLIP, HITS-CLIP, CLIP-seq, or CLASH, whereas two interactions, both involving hsa-miR-192-5p, were supported by functional expression-based evidence. Detailed assay-level evidence for each interaction is provided in Supplementary File 8.

### 3.9 Shared module-targeting miRNAs show predicted sequence compatibility with flaviviral RNA

Screening the eight shared module-targeting miRNAs against the CDS and 3′UTR partitions of ZIKV PRVABC59, ZIKV MR766, and DENV-2 NGC identified 112 retained seed-compatible sites across 23 of the 24 possible miRNA–genome pairs (95.8%; Supplementary File 9). Of these, 34 sites (30.4%) were identified in strict mode through exact seed complementarity, whereas 78 sites (69.6%) were identified in relaxed mode allowing a single G:U wobble. Strict-mode predictions were present in 12 of the 24 possible miRNA–genome pairs, whereas relaxed-mode predictions occurred in 23 pairs. Only one combination, hsa-let-7b-5p with ZIKV PRVABC59, contained no retained prediction. Most predicted sites occurred within coding regions (108/112, 96.4%), with four sites (3.6%) located in 3′UTRs.

Prediction density differed substantially among miRNAs and viral references. hsa-miR-361-3p generated the largest number of retained sites (27), followed by hsa-miR-30e-5p (21), hsa-miR-192-5p (15), hsa-miR-17-5p and hsa-miR-93-5p (13 each), hsa-miR-140-3p (11), hsa-miR-548ag (7), and hsa-let-7b-5p (5). At the viral-reference level, 45 sites were identified in ZIKV MR766, 37 in ZIKV PRVABC59, and 30 in DENV-2 NGC. Aggregation by miRNA–genome pair showed substantial variation in both retained-site number and mean duplex minimum free energy (MFE) (Figure 7; Supplementary Table S7). Among the 23 pairs containing at least one prediction, 11 had a mean MFE ≤ −10 kcal/mol and were classified as higher-priority pairs according to the predefined miRNAProtPred energy framework, whereas 12 had mean MFE values > −10 kcal/mol and were categorized as lower-priority pairs.

**Figure 7.**
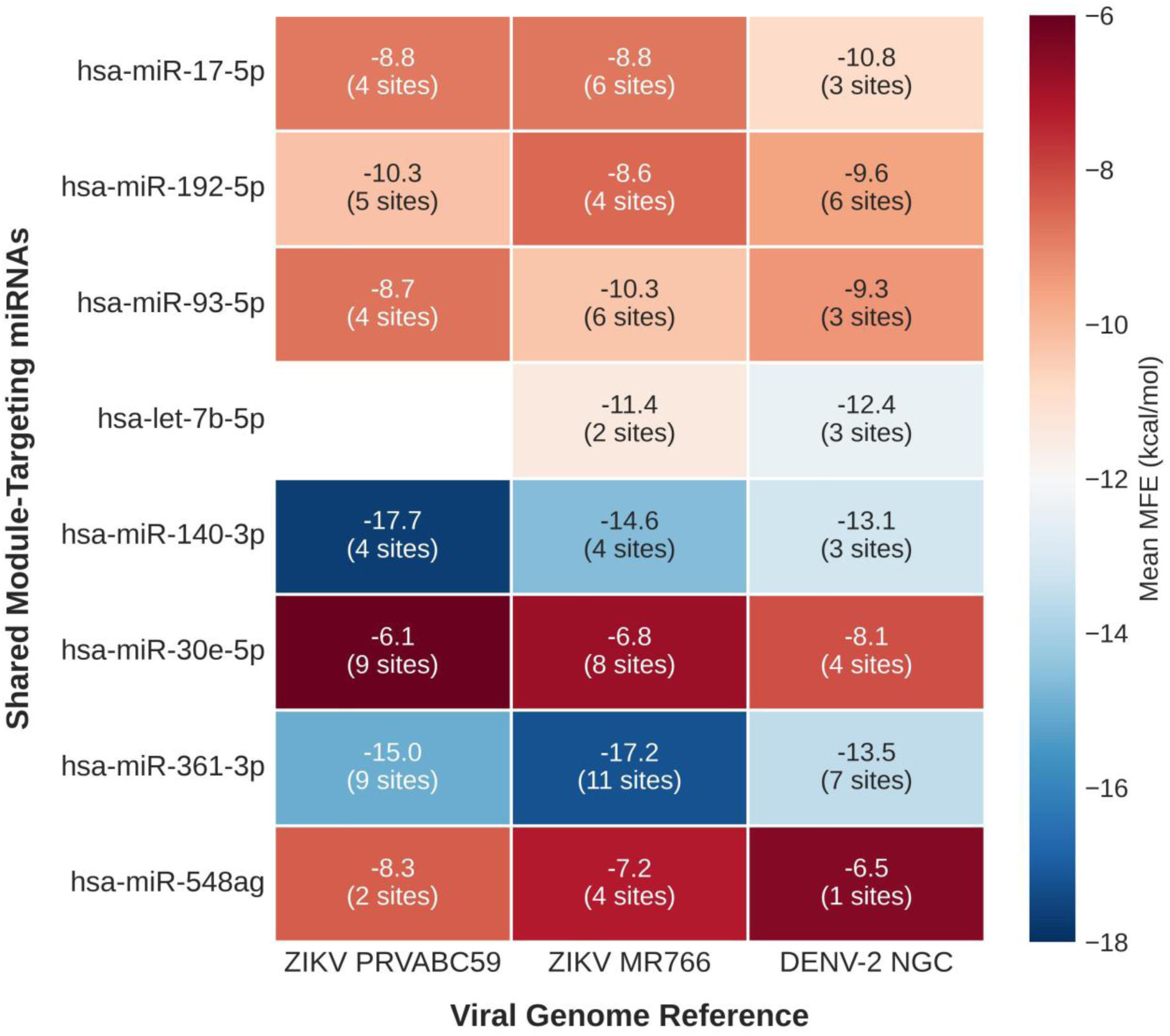
Predicted viral-RNA interaction profiles of the eight shared module-targeting miRNAs across ZIKV and DENV reference genomes. Heatmap summarizing retained seed-compatible predictions for eight shared module-targeting miRNAs across ZIKV PRVABC59, ZIKV MR766, and DENV-2 NGC. Each cell shows the mean minimum free energy (MFE; kcal/mol) of retained predictions, with the number of predicted sites in parentheses. A total of 112 sites were identified across 23 of 24 possible miRNA–genome pairs; the blank cell indicates no retained prediction for hsa-let-7b-5p against ZIKV PRVABC59. More negative MFE values indicate more favorable predicted duplex formation. These predictions indicate computational sequence compatibility and do not establish intracellular miRNA–viral RNA binding or antiviral activity.

Across the 112 individual sites, MFE values ranged from −19.9 to −3.6 kcal/mol, with a median of −9.6 kcal/mol. Using the predefined miRNAProtPred energy categories, 16 sites (14.3%) were classified as extremely strong (MFE ≤ −15 kcal/mol), 28 (25.0%) as strong (> −15 to ≤ −12 kcal/mol), 10 (8.9%) as moderate (> −12 to ≤ −10 kcal/mol), and 58 (51.8%) as weak (> −10 kcal/mol). Thus, 44 of 112 sites (39.3%) had MFE ≤ −12 kcal/mol and 54 of 112 (48.2%) had MFE ≤ −10 kcal/mol. The strongest individual prediction was hsa-miR-361-3p targeting the CDS of ZIKV MR766 at position 2720 in strict mode, with an MFE of −19.9 kcal/mol. This site-level value was distinct from the corresponding pair-level mean MFE of −17.24 kcal/mol. These predictions indicate sequence and thermodynamic compatibility between the selected host miRNAs and flaviviral RNAs but do not by themselves establish intracellular binding, viral repression, or antiviral activity.

### 3.10 Reciprocal screening identifies 23 virus-specific miRNAs with predicted cross-virus RNA compatibility

Reciprocal screening extended the analysis beyond the shared-miRNA set by evaluating virus-specific downregulated miRNAs with experimentally supported interactions involving at least one module gene against the opposing viral references. Among the 74 DENV-specific miRNAs, 18 had experimentally supported interactions with at least one of the eight module genes, and 7 of these retained at least one predicted interaction with either ZIKV PRVABC59 or ZIKV MR766. Among the 148 ZIKV-specific miRNAs, 57 had experimentally supported module-gene interactions, of which 16 retained at least one predicted interaction with DENV-2 NGC. The final reciprocal-screening set therefore comprised 23 reciprocal-screening candidates. with at least one retained viral-RNA prediction (Supplementary Table S8; Supplementary File 10).

Across these 23 candidates, 215 predicted viral-RNA sites were retained. Of these, 62 (28.8%) were identified in strict mode and 153 (71.2%) in relaxed mode. Most predicted sites occurred within coding regions (209/215, 97.2%), whereas 6 sites (2.8%) occurred within 3′UTRs. Six candidates showed predicted sites in both CDS and 3′UTR regions: hsa-miR-16-5p, hsa-miR-26a-5p, hsa-miR-30c-5p, hsa-miR-146b-5p, hsa-miR-491-5p, and hsa-miR-655-3p. The remaining 17 candidates showed retained predictions restricted to the CDS. Dual-region coverage was considered an additional descriptive feature of the predicted interactions rather than evidence of biological activity. The MFE distribution of the 215 reciprocal predictions is shown in Figure 8B. Fifty-seven sites (26.5%) had MFE ≤ −12 kcal/mol, 51 (23.7%) had MFE values between −12 and −10 kcal/mol, and 107 (49.8%) had MFE > −10 kcal/mol. Overall, 108 of 215 sites (50.2%) had MFE ≤ −10 kcal/mol, compared with 54 of 112 sites (48.2%) in the shared-miRNA analysis shown in Figure 8A. These energy categories were used for computational prioritization only and do not establish intracellular viral-RNA binding or antiviral activity. Prior ZIKV- and DENV-related literature was also reviewed for the 23 reciprocal-screening candidates to provide biological context. Because the extent and type of previous evidence differed among individual miRNAs, literature status was used for contextualization rather than as an additional exclusion criterion. The detailed ZIKV/DENV literature assignments and supporting DOI records for each candidate are provided in Supplementary Table S9. Thus, all 23 candidates were retained as sequence-compatible reciprocal-screening candidates, with their prior literature support reported separately.

**Figure 8.**
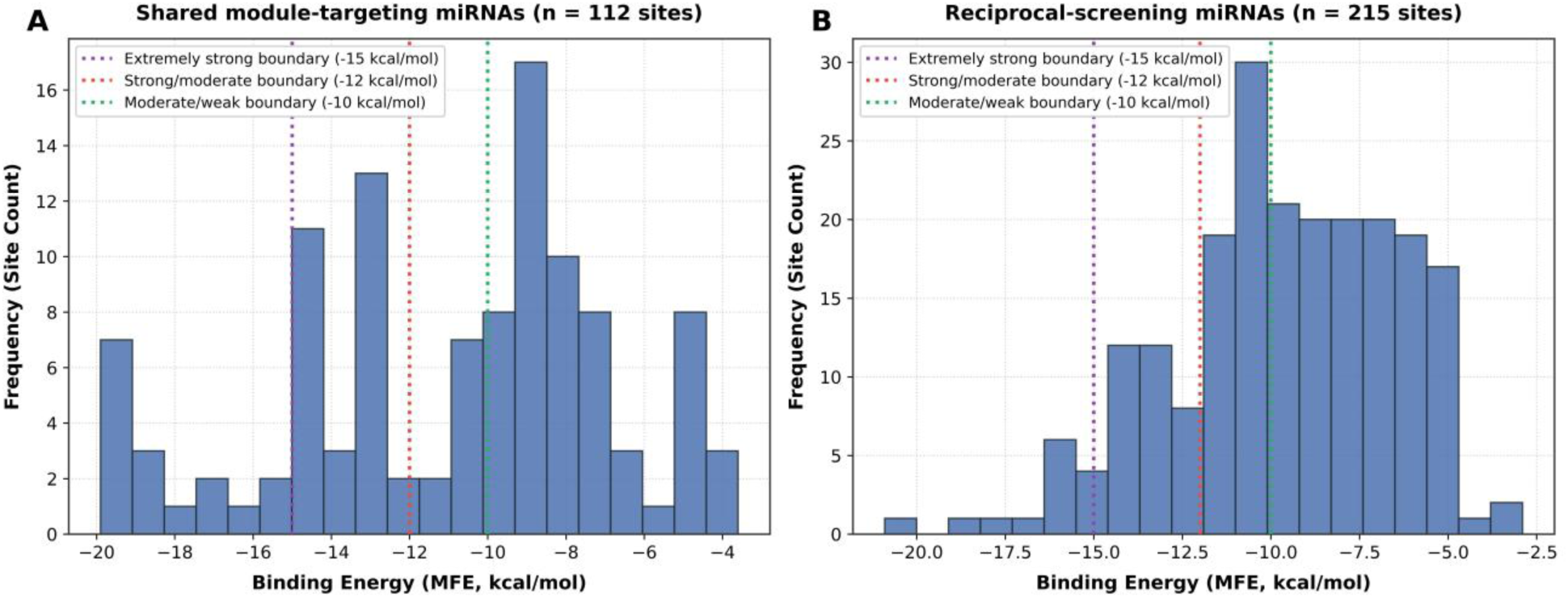
Distribution of predicted miRNA–viral RNA duplex minimum free energies. (A) MFE distribution of 112 sites predicted for the eight shared module-targeting miRNAs. (B) MFE distribution of 215 sites from the reciprocal cross-virus screen. Dashed lines indicate the predefined miRNAProtPred energy-category boundaries at −15, −12, and −10 kcal/mol; more negative values indicate more favorable predicted duplex formation. These categories are used for computational prioritization and do not represent statistical significance or evidence of intracellular binding or antiviral activity.

### 3.11 All eight module genes are pharmacologically accessible

DGIdb mapping identified nine retained compounds with reported associations spanning all eight module genes (Table 5). The retrieved evidence was heterogeneous: some associations were annotated as inhibitor or activator relationships, whereas several were literature-derived expression effects curated through CTD. Thus, these records indicate reported compound–gene associations rather than direct evidence of physical binding or druggability. Eight of the nine retained compounds are approved for indications unrelated to viral infection, whereas acadesine remains investigational. They are therefore presented as candidate experimental perturbation tools rather than proposed antiviral therapies.

**Table 5.** DGIdb-derived compound–gene associations involving the eight-gene module. Interaction types and source databases are reported as retrieved from DGIdb. These associations do not necessarily indicate direct binding, inhibition, activation, or established druggability.

| **Compound** | **Target gene(s)** | **Interaction type** | **Source(s)** | **Mechanistic context** | **Regulatory status** |
|---|---|---|---|---|---|
| Methotrexate | ASNS, MTHFD2 | inhibitor, other | DrugBank, ChEMBL | One-carbon metabolism | Approved |
| Bortezomib | DNAJB9, HERPUD1 | literature-derived expression effect | CTD | Proteasome inhibition / ER-stress modulation | Approved |
| Lithium carbonate | ASNS, DDIT3 | literature-derived expression effect | CTD | Cellular stress-response modulation | Approved |
| Metformin | DDIT4 | activator, other | DrugBank, CTD | mTORC1/AMPK-associated modulation | Approved |
| Acadesine | DDIT4 | activator | ChEMBL, CTD | AMPK-associated metabolic modulation | Investigational |
| N-Acetylcysteine | CHAC1, CTH | literature-derived expression effect | CTD | Redox and glutathione-associated modulation | Approved |
| Midostaurin | MTHFD2 | inhibitor | DrugBank, ChEMBL | Kinase-inhibitor pharmacology | Approved |
| Tamoxifen | HERPUD1 | literature-derived expression effect | CTD | ER/UPR-associated modulation | Approved |
| Disulfiram | CHAC1 | literature-derived expression effect | CTD | Redox-associated modulation | Approved |

Four compounds were associated with two module genes: methotrexate with ASNS and MTHFD2, bortezomib with DNAJB9 and HERPUD1, lithium carbonate with ASNS and DDIT3, and N-acetylcysteine with CHAC1 and CTH. Together, these associations span seven of the eight module genes, while DDIT4 was represented by metformin and acadesine. Because several relationships are literature-derived expression associations rather than direct target-inhibition records, these compounds should be interpreted as tools for testing module-associated responses rather than as evidence that all eight genes are conventionally druggable. The corresponding compound–gene association network is shown in Figure 9.

**Figure 9.**
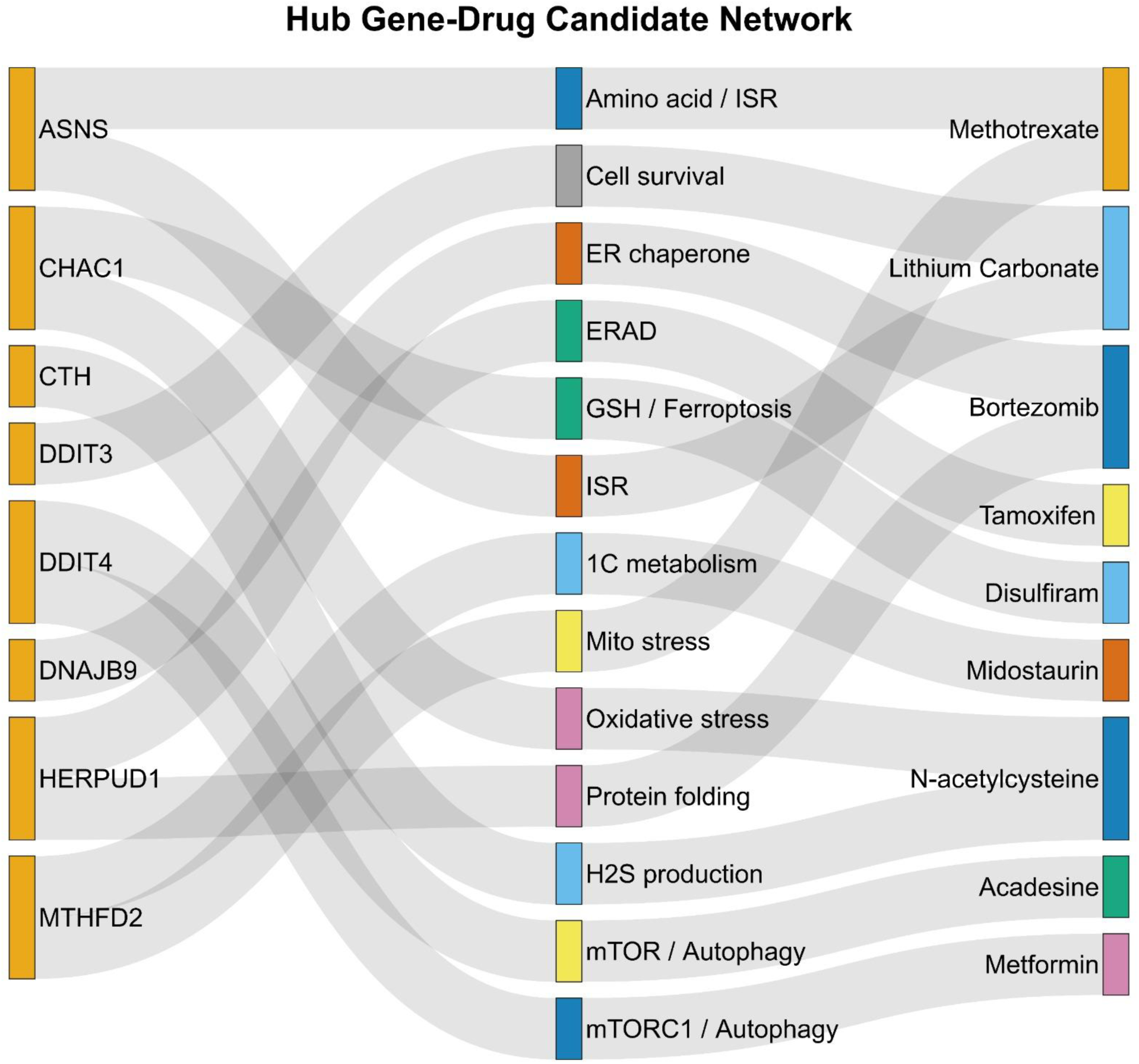
Functional context of DGIdb-derived compound–gene associations involving the eight-gene host module. Sankey diagram linking the eight module genes to representative biological processes and nine retained compounds identified through DGIdb mapping. The intermediate functional categories summarize the biological context of each gene–compound relationship and do not imply direct mechanistic pathways. DGIdb associations include heterogeneous evidence types, including inhibitor, activator, and literature-derived expression relationships; therefore, the links should not be interpreted uniformly as direct binding, established druggability, or antiviral activity.

### 3.12 Integrated model of host stress responses and candidate miRNA regulation

The integrated analysis supports a layered model linking a cross-virus eight-gene host stress module with candidate miRNA regulation and predicted viral-RNA interactions (Figure 10). The transcriptional pattern is consistent with canonical UPR/ISR-associated activation as the primary explanation for module induction, while the eight shared module-targeting miRNAs provide a potential complementary post-transcriptional layer. Because miRNA and mRNA measurements were derived from independent studies, the present data do not establish miRNA-mediated de-repression as the cause of module induction.

**Figure 10.**
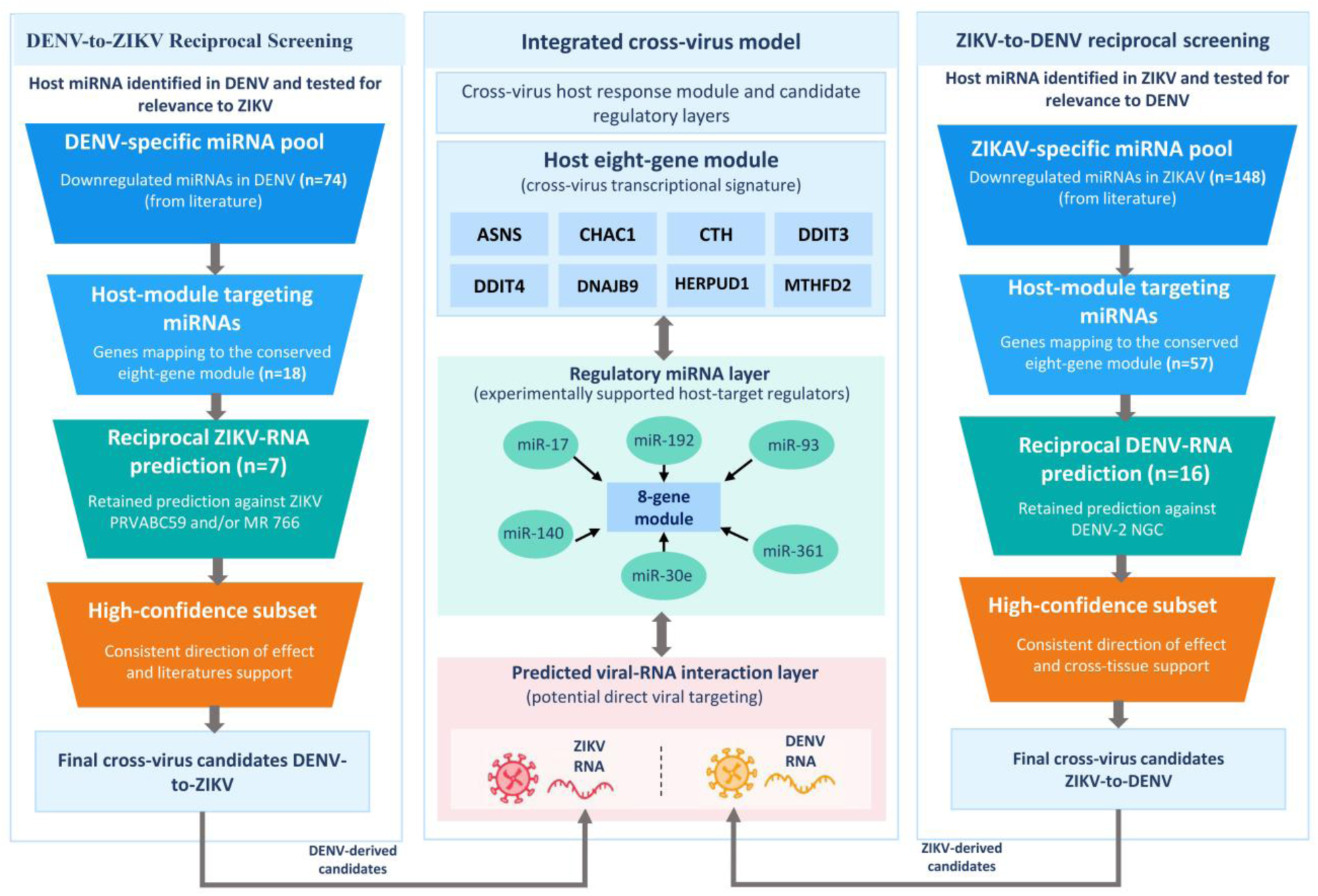
Integrated model of the cross-virus host module, candidate miRNA regulation, and reciprocal viral-RNA compatibility. The central model summarizes the eight-gene host stress-response module, eight shared module-targeting miRNAs with experimentally supported host-gene relationships, and computationally predicted miRNA–viral RNA compatibility. Reciprocal screening identified 7 DENV-specific miRNAs with retained ZIKV-RNA predictions and 16 ZIKV-specific miRNAs with retained DENV-RNA predictions. Host-target relationships are experimentally supported, whereas viral-RNA links are sequence-based predictions and do not establish intracellular binding or antiviral activity.

Sequence-based screening further identified predicted miRNA–viral RNA compatibility, including 7 DENV-specific miRNAs with retained ZIKV predictions and 16 ZIKV-specific miRNAs with retained DENV predictions. These relationships remain computational candidates for experimental testing. Overall, the model distinguishes transcriptional stress-response activation, experimentally supported miRNA–host-gene interactions and predicted miRNA–viral RNA compatibility as separate but potentially interacting regulatory layers.

## 4 Discussion

This study integrated single-cell and bulk transcriptomic evidence to identify a compact host response shared across ZIKV and DENV infection and then examined whether infection-associated miRNAs could contribute an additional regulatory layer. The sequential selection workflow converged on eight co-upregulated genes—ASNS, CHAC1, CTH, DDIT3, DDIT4, DNAJB9, HERPUD1, and MTHFD2—whose functional annotations are concentrated in ER stress, unfolded-protein-response, integrated-stress-response, amino-acid, redox, and one-carbon metabolic processes. The strong induction and functional composition of this module are consistent with canonical UPR/ISR-associated transcriptional activation as a primary explanation for the observed response. The miRNA analysis therefore identifies a possible complementary post-transcriptional component rather than an alternative explanation for module induction.

Eight miRNAs reported as downregulated in both ZIKV and DENV contexts had experimentally supported relationships with six of the eight module genes, comprising 11 miRNA–host-gene interactions. These relationships were unevenly distributed: DDIT4 and DNAJB9 each had three shared-miRNA associations, HERPUD1 had two, and ASNS, CTH, and MTHFD2 each had one, whereas no shared-miRNA interaction was identified for CHAC1 or DDIT3. This pattern is compatible with differential regulatory redundancy among module components, but its statistical enrichment was not evaluated against a matched random-miRNA or permutation-derived null. The network architecture is therefore interpreted as a testable regulatory hypothesis, not as evidence that the observed ensemble coverage is greater than expected by chance. Because the miRNA and mRNA measurements originated from different studies, the present analysis also cannot establish within-sample anti-correlation or causal miRNA-mediated de-repression.

The bystander analyses further indicate that module activity is context dependent. In Huh7.5 cells, the 18-gene co-upregulated signature was descriptively higher in infected cells, but only two biological replicates were available per condition, limiting inferential interpretation. In moDCs, infected-versus-mock module activity increased modestly after multiple-testing correction, whereas the remaining pairwise comparisons were not significant despite extensive genome-wide transcriptional remodeling in both infected and bystander cells. These findings argue against treating the signature as a universal marker of direct infection. GSE161783 also contributed to the hepatic-lineage selection step, so its subsequent use for infection-state characterization should not be regarded as fully independent validation.

The viral-RNA screening provides a second, strictly computational layer. Screening the eight shared module-targeting miRNAs identified 112 retained seed-compatible sites across the three viral references. These predictions nominate specific miRNA–genome combinations for experimental testing but do not demonstrate intracellular binding, RISC occupancy, structural accessibility, or an effect on viral replication. No matched sequence-shuffling or seed-frequency null was implemented in the present analysis, so the number of retained sites cannot be interpreted as enrichment above a genomic background. In addition, the viral-RNA analysis relied on the authors’ previously developed miRNAProtPred framework. Comparison with an independent miRNA–RNA prediction method would provide an important orthogonal assessment and reduce dependence on a single prediction framework.

Reciprocal screening extended this analysis to virus-specific miRNAs. Seven DENV-specific module-targeting miRNAs retained predictions against ZIKV RNA, and 16 ZIKV-specific miRNAs retained predictions against DENV-2 RNA, yielding 23 active reciprocal-screening candidates. Six candidates contained predictions in both CDS and 3′UTR regions, although dual-region coverage was treated as a descriptive property rather than evidence of greater biological activity. Literature review was used only to document previous ZIKV- and DENV-related observations for these candidates and did not determine inclusion or exclusion. This separation between computational prediction and literature context avoids equating absence of a published report with novelty or biological superiority.

The pharmacological analysis provides a parallel route for experimental interrogation of the host module. DGIdb mapping identified nine retained compounds with reported associations spanning all eight module genes. However, the underlying evidence is heterogeneous: some records describe inhibitor or activator relationships, whereas others are literature-derived expression associations. Consequently, a DGIdb record should not be interpreted as proof of direct physical binding, conventional target druggability, or antiviral activity. The compounds are most appropriately viewed as experimental perturbation tools for testing whether manipulation of module-associated processes alters host or viral phenotypes.

Several limitations constrain the scope of these conclusions. The study reuses public datasets generated using different cell types, viral strains, multiplicities of infection, sampling times, and sequencing protocols. In GSE80434, the DENV and ZIKV contrasts used separate mock-control groups, introducing additional between-contrast heterogeneity. The Huh7.5 arm of GSE161783 had only two replicates per condition, and Huh7.5 cells have impaired RIG-I signaling, which limits generalization of innate immune responses observed in this model (Sumpter et al., 2005). The miRNA evidence was assembled from heterogeneous published materials, including serum-derived profiles in some source studies, whereas much of the host mRNA evidence was obtained from cultured-cell infection models. This mismatch further limits direct correspondence between miRNA abundance and host-gene expression. The ZIKV miRNA pool also partly reused the authors’ previous literature compilation, while the viral-RNA predictions used the authors’ previously developed miRNAProtPred workflow. Independent datasets and orthogonal prediction tools would therefore strengthen external validation of the regulatory layer.

Additional limitations apply to the sequence and pharmacological analyses. Neither the host-miRNA coverage pattern nor the viral seed-match predictions were evaluated against matched permutation-based null models in the present study. The DENV-2 NGC genome was used as a serotype-level prediction reference rather than the exact infecting isolate for every transcriptomic dataset, so sequence variation may alter individual predicted sites. DGIdb evidence is association based and heterogeneous in mechanism, and the pharmacological analysis does not establish direct target engagement or therapeutic potential. These considerations define the current work as hypothesis generating and specify the controls needed for subsequent validation.

The most informative next step would be matched miRNA and mRNA profiling in the same ZIKV- and DENV-infected systems while distinguishing directly infected from bystander cells. Candidate-miRNA perturbation with mimics or inhibitors could then determine whether changes in miRNA abundance alter the corresponding host genes, while perturbation of UPR/ISR-associated transcriptional pathways would help separate transcriptional activation from any additional contribution of miRNA-mediated regulation. Reporter assays, AGO-associated RNA assays, and measurements of infectious viral output could test the predicted viral-RNA interactions directly. For computational validation, matched sequence-randomization controls and comparison with an independent miRNA–RNA prediction method would provide important complementary evidence.

In summary, the analysis identifies a reproducible eight-gene cross-virus stress-response module and places it within a layered regulatory framework. Canonical UPR/ISR-associated transcriptional activation provides the most direct explanation for module induction, while the shared miRNA relationships define a complementary hypothesis that requires matched experimental validation. Sequence-based predictions nominate specific miRNA–viral RNA interactions for testing, and DGIdb associations provide pharmacological tools for perturbing module-associated processes. Together, these results establish experimentally tractable hypotheses linking host stress responses, miRNA regulation, and viral RNA without inferring causality, direct antiviral activity, or therapeutic efficacy from the computational evidence alone.

## Author Contributions

SD: Conceptualization, Methodology, Investigation, Data curation, Formal analysis, Visualization, Writing – original draft, Writing – review & editing. JS: Methodology, Investigation, Formal analysis, Visualization, Validation, Writing – original draft, Writing – review & editing. SS: Data curation, Formal analysis, Validation, Writing – review & editing. AT: Data curation, Formal analysis, Writing – review & editing. DM: Formal analysis, Validation, Supervision, Writing – review & editing. SL: Supervision, Project administration, Funding acquisition, Writing – review & editing.

## Ethics Statement

Ethical review and approval were not required for this study because it involved secondary computational analysis of publicly available, de-identified datasets and did not involve the recruitment of new human participants or animals. Ethical approval and informed-consent procedures for the original studies were reported by the respective investigators and are described in the associated publications and public dataset records.

## Data and code availability statement

The transcriptomic datasets analyzed in this study are publicly available from the NCBI Gene Expression Omnibus (GEO) under accession numbers GSE110496, GSE80434, GSE110512, and GSE161783, with raw sequencing data obtained from the corresponding Sequence Read Archive (SRA) submissions. Viral reference sequences used for miRNA–viral RNA screening are available from NCBI GenBank/RefSeq under accession numbers KX377337.1 (ZIKV PRVABC59), NC_012532.1 (ZIKV MR766), and NC_001474.2 (DENV-2 New Guinea C). Mature human miRNA identifiers and sequences were standardized using miRBase release 22.1. Experimentally supported miRNA–target interactions were obtained from miRTarBase, and gene–compound associations were retrieved from DGIdb version 4.0 (accessed September 2026). The analysis scripts used for single-cell quality control and differential-expression analysis, bulk RNA-seq processing and differential-expression analysis, cross-virus concordance testing, the seven-stage gene-selection workflow, ssGSEA, miRNA integration and target mapping, viral-RNA sequence screening, and generation of study figures and derived tables are publicly available through the project GitHub repository: https://github.com/JaykishanJ/Integrated-analysis-of-Zika-and-Dengue-. The miRNA–viral RNA predictions were generated using the miRNAProtPred workflow described in the corresponding publication (Dutta et al., 2026a). The complete derived datasets supporting the analyses are provided as Supplementary Files 1–10 and Supplementary Tables S1–S9 accompanying this article.

## Generative AI Statement

During the preparation and revision of this manuscript, the authors used Perplexity Pro for language editing, grammatical correction, and improvement of readability. The tool was not used to generate or analyze the underlying research data, perform statistical analyses, or make independent scientific conclusions. All AI-assisted text was critically reviewed, verified, and edited by the authors, who take full responsibility for the accuracy, originality, integrity, and final content of the manuscript.

## Supplementary Material

The following supplementary materials accompany this manuscript.

**Supplementary File 1.** Single-cell differential-expression and continuous viral-load association results for GSE110496.

**Supplementary File 2.** Gene-level differential-expression statistics for the 138-gene bulk concordant core retained at Stage 5.

**Supplementary File 3.** Complete functional over-representation analysis of the unified eight-gene host stress module.

**Supplementary File 4.** Viral reference genome partition coordinates used for miRNA–viral RNA prediction.

**Supplementary File 5.** Software environment, package versions, and computational resources.

**Supplementary File 6.** Standardized 239-miRNA infection-associated master pool used in the ZIKV–DENV analysis.

**Supplementary File 7.** Complete experimentally supported miRNA–target interaction mapping for the 239-miRNA infection-associated master pool.

**Supplementary File 8.** Experimental evidence classification of the 11 miRNA–module-gene interactions contributed by the eight shared module-targeting miRNAs.

**Supplementary File 9.** Site-level predicted miRNA–viral RNA interactions for the eight shared module-targeting miRNAs.

**Supplementary File 10.** Site-level predicted miRNA–viral RNA interactions for the 23 reciprocal cross-virus screening candidates.

**Supplementary Table S1.** Gene-filtering criteria applied during single-cell differential-expression analysis.

**Supplementary Table S2.** Per-dataset differential expression across the six primary infection contrasts.

**Supplementary Table S3.** Composition and directional classification of the 23-gene single-cell cross-virus consensus signature.

**Supplementary Table S4.** Bystander-control analysis of the single-cell-derived 18-gene co-upregulated signature in GSE161783.

**Supplementary Table S5.** Functional over-representation of the unified eight-gene module.

**Supplementary Table S6.** Shared miRNAs and their experimentally supported targets within the eight-gene module.

**Supplementary Table S7.** Pair-level predicted miRNA–viral RNA interaction summary for the eight shared module-targeting miRNAs across ZIKV PRVABC59, ZIKV MR766, and DENV-2 NGC.

**Supplementary Table S8.** Reciprocal cross-virus miRNA candidates with experimentally supported module targets and predicted viral-RNA genomic coverage.

**Supplementary Table S9.** Literature contextualization of the 23 reciprocal cross-virus miRNA candidates.

**Supplementary Figure S1.** Single-cell RNA-seq quality-control metrics and infection-state assignment for GSE110496.

**Supplementary Figure S2.** Single-cell clustering, viral-load distribution, infection-state composition, functional module scores, and clustering-stability diagnostics for GSE110496.

**Supplementary Figure S3.** Bulk RNA-seq quality-control and differential-expression diagnostics for GSE161783.

**Supplementary Figure S4.** Bulk RNA-seq quality-control and differential-expression diagnostics for GSE80434.

**Supplementary Figure S5.** Bulk RNA-seq quality-control and differential-expression diagnostics for GSE110512.

**Supplementary Figure S6.** STRING-based protein–protein association network of the predefined eight-gene host module.

