## Supplementary material for "Integrative transcriptomic and microRNA analysis of a conserved host ER stress module in Zika and dengue virus infection": Supplementary Figure.docx

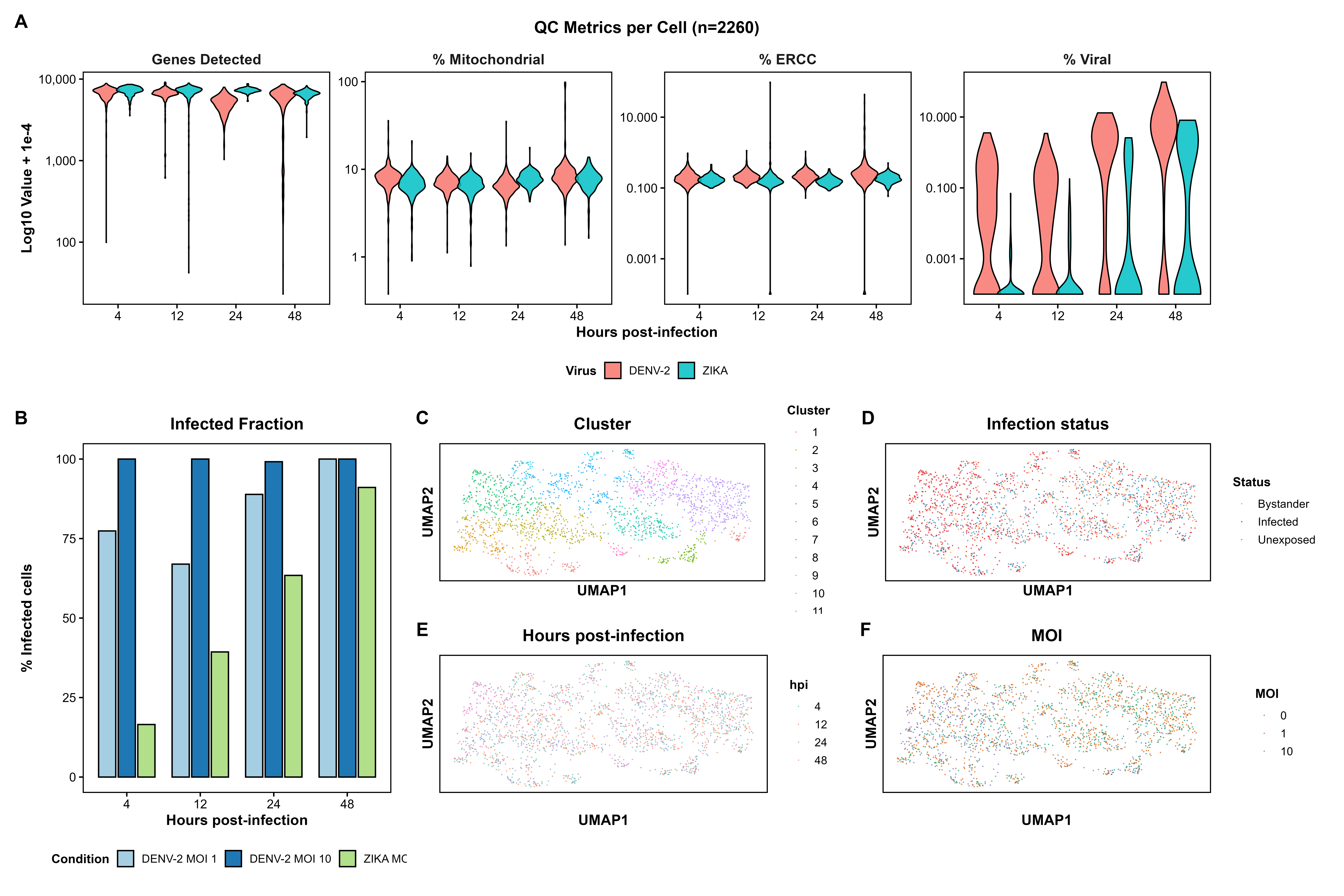

**Supplementary Figure S1. Quality control and global structure of the virus-inclusive single-cell RNA-seq dataset.** (A) Distribution of per-cell quality-control metrics, including detected genes, mitochondrial-read fraction, ERCC spike-in fraction, and viral RNA fraction, across infection time points and virus conditions. (B) Fraction of infected cells across time points for the DENV-2 MOI 1, DENV-2 MOI 10, and ZIKV MOI 1 conditions. (C) UMAP representation of retained cells colored by transcriptionally defined cluster. (D) UMAP representation colored by infection state (unexposed, bystander, or infected). (E) UMAP representation colored by hours post-infection. (F) UMAP representation colored by multiplicity of infection (MOI).

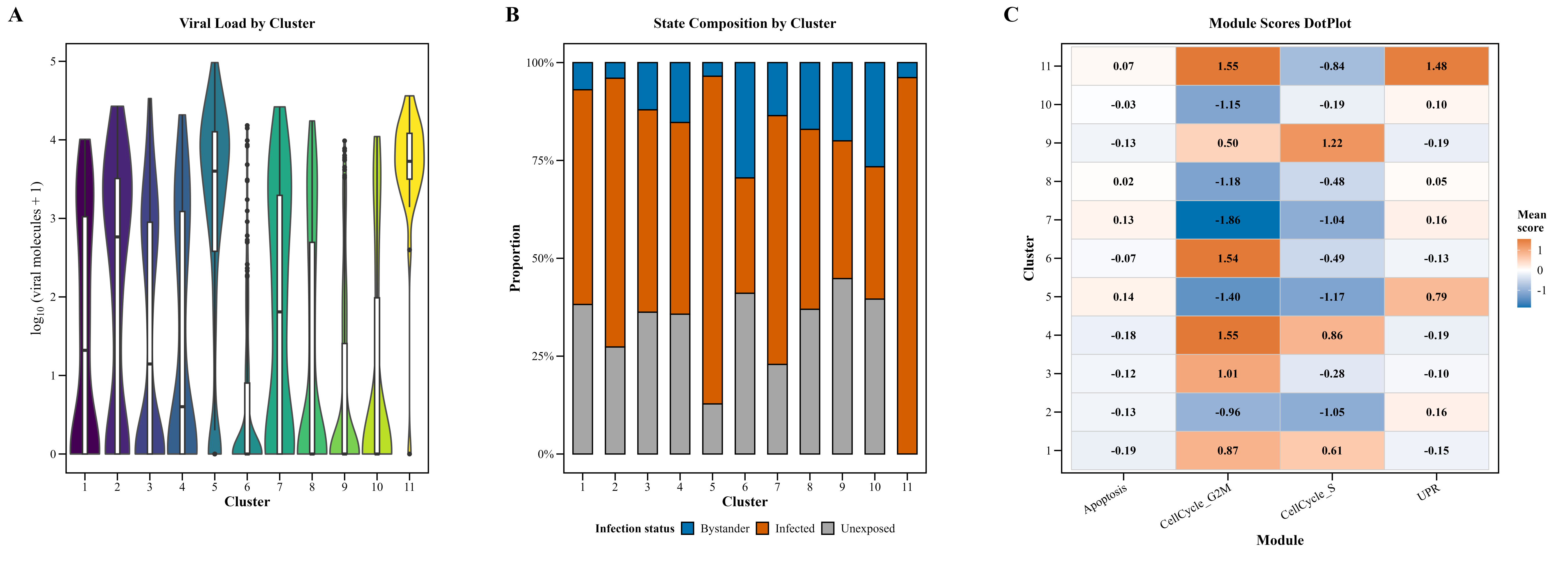

**Supplementary Figure S2**. **Single-cell cluster characteristics across infection states.** (A) Distribution of intracellular viral load across transcriptionally defined clusters. (B) Relative proportions of unexposed, bystander, and infected cells within each cluster. (C) Mean functional module scores across clusters for apoptosis, G2/M cell-cycle, S-phase cell-cycle, and unfolded-protein-response programs.

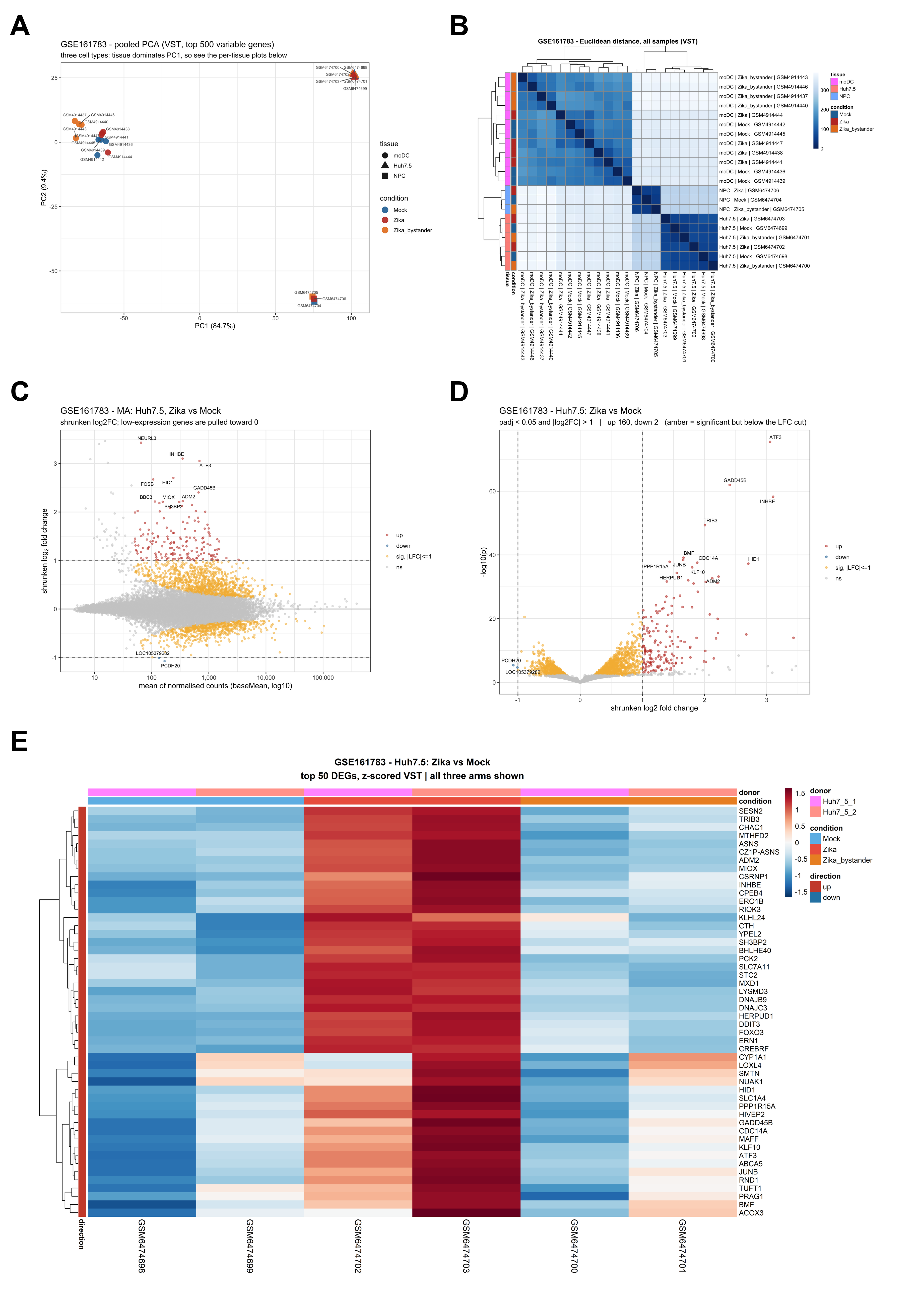

**Supplementary Figure S3. Diagnostic evaluation of the GSE161783 bulk RNA-seq dataset.** (A) Principal-component analysis of variance-stabilized expression profiles across the available GSE161783 cell types, including Huh7.5 cells, monocyte-derived dendritic cells (moDCs), and neural progenitor cells (NPCs), under their corresponding experimental conditions. (B) Hierarchically clustered Euclidean-distance matrix of variance-stabilized sample profiles, illustrating within-group similarity and the dominant separation among cell types. (C) MA plot for the Huh7.5 ZIKV-versus-mock contrast, showing shrunken log2 fold changes across the expression range. (D) Volcano plot for the Huh7.5 ZIKV-versus-mock comparison using the study-wide differential-expression criteria. (E) Heatmap of the top differentially expressed genes in the Huh7.5 comparison, based on variance-stabilized expression values.

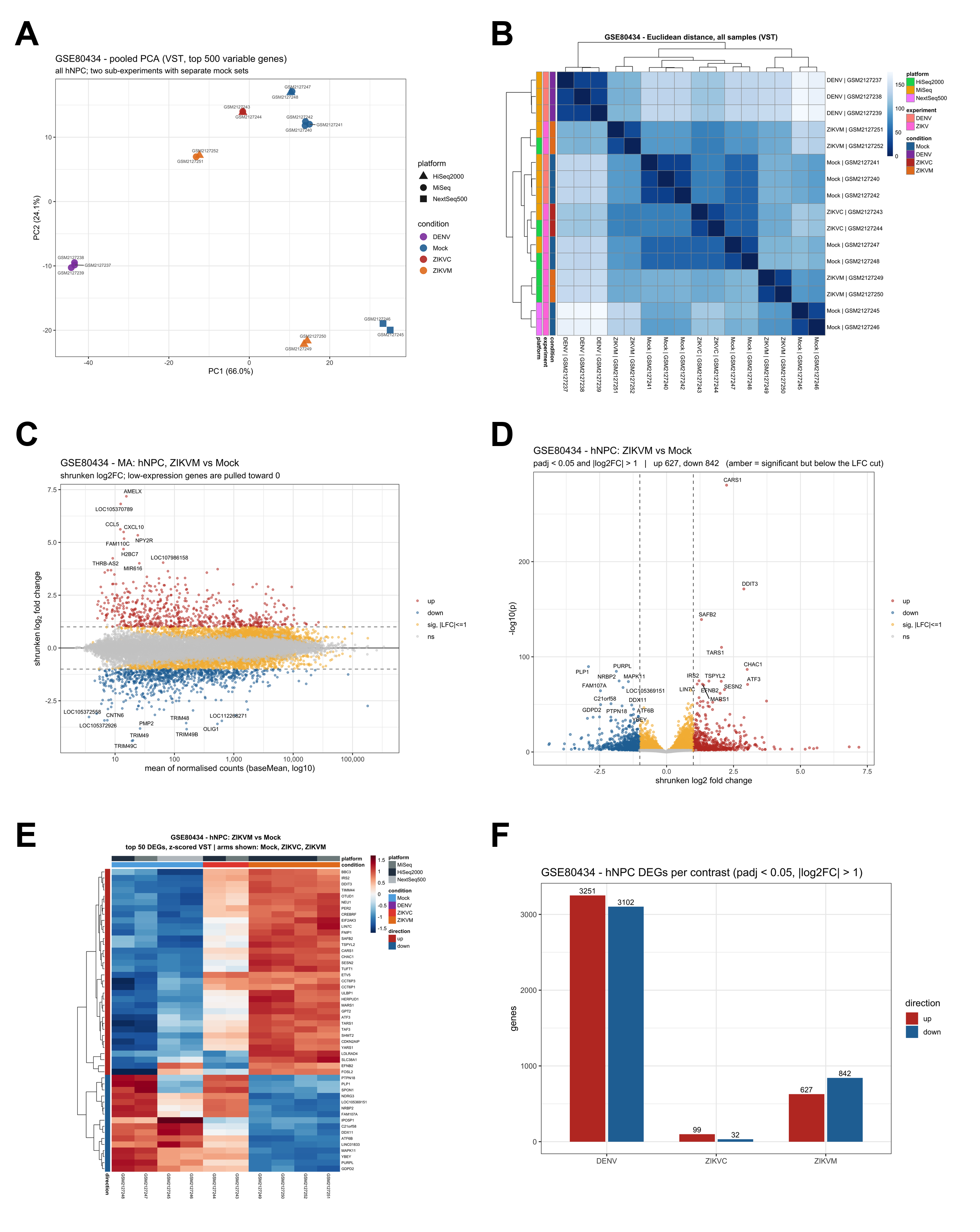

**Supplementary Figure S4. Diagnostic evaluation and differential-expression characteristics of GSE80434.** (A) Principal-component analysis of variance-stabilized expression profiles from human neural progenitor-cell samples exposed to DENV-2, Asian-lineage ZIKV (ZIKV-C), African-lineage ZIKV (ZIKV-M), or corresponding mock conditions. (B) Hierarchically clustered Euclidean-distance matrix of variance-stabilized sample profiles. (C) MA plot for the ZIKV-M-versus-mock contrast, showing shrunken log2 fold changes across the expression range. (D) Volcano plot for the ZIKV-M-versus-mock contrast using the study-wide differential-expression criteria of adjusted P < 0.05 and |shrunken log2FC| > 1. (E) Heatmap of the top 50 differentially expressed genes from the ZIKV-M-versus-mock contrast, displayed as row-wise z-scored variance-stabilized expression values across the analyzed samples. (F) Numbers of significantly upregulated and downregulated genes identified in the DENV-2, ZIKV-C, and ZIKV-M contrasts using adjusted P < 0.05 and |shrunken log2FC| > **1.**

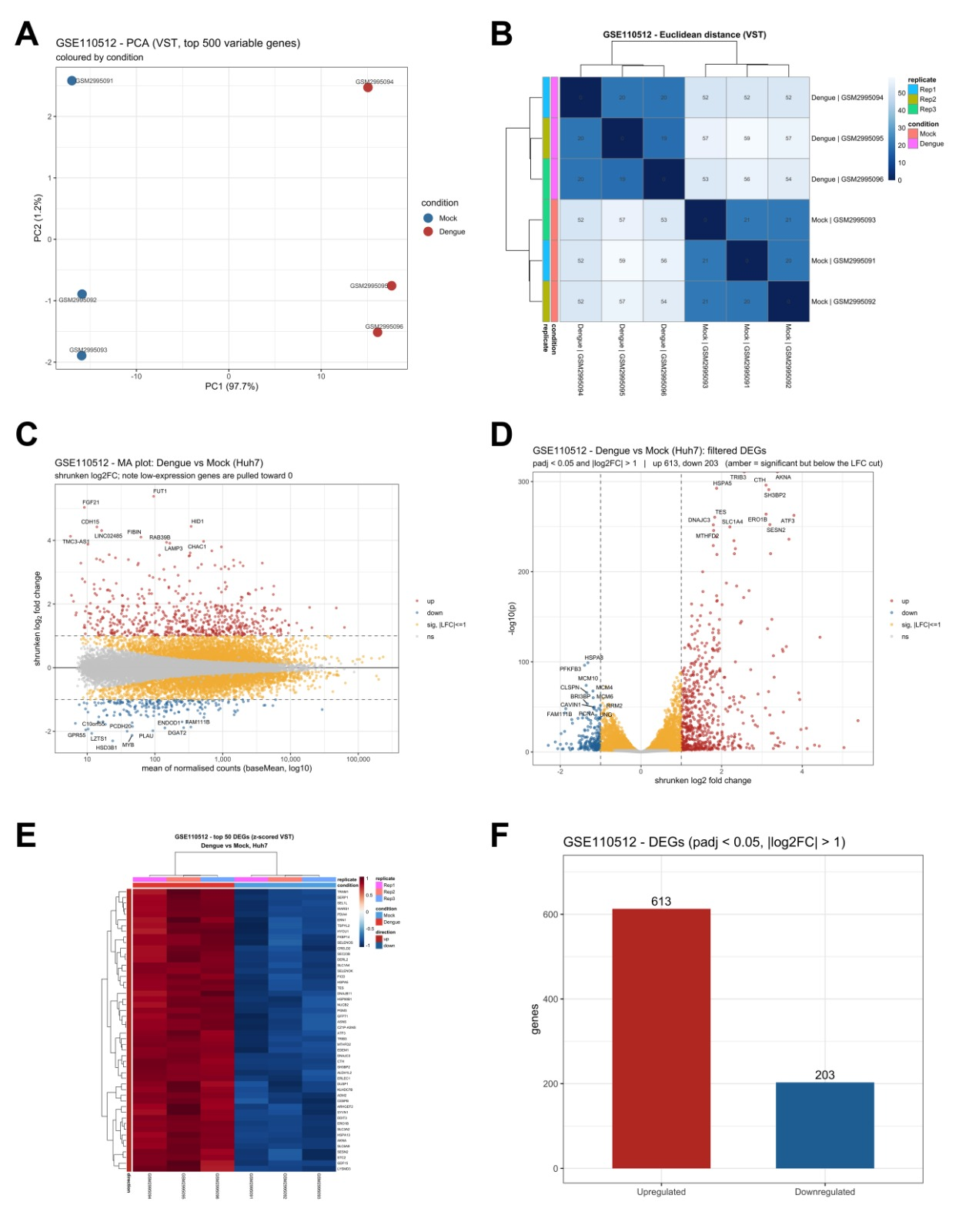

**Supplementary Figure S5. Diagnostic evaluation and differential-expression characteristics of GSE110512.** (A) Principal-component analysis of variance-stabilized expression profiles from DENV-2-infected and mock Huh7 samples. (B) Hierarchically clustered Euclidean-distance matrix showing sample-level similarity after variance-stabilizing transformation. (C) MA plot for the DENV-2-versus-mock contrast, showing shrunken log2 fold changes across the expression range. (D) Volcano plot for the DENV-2-versus-mock contrast using the study-wide differential-expression criteria of adjusted P < 0.05 and |shrunken log2FC| > 1. (E) Heatmap of the top 50 differentially expressed genes from the DENV-2-versus-mock contrast, displayed as row-wise z-scored variance-stabilized expression values across infected and mock samples. (F) Numbers of significantly upregulated and downregulated genes identified in the DENV-2-versus-mock contrast.

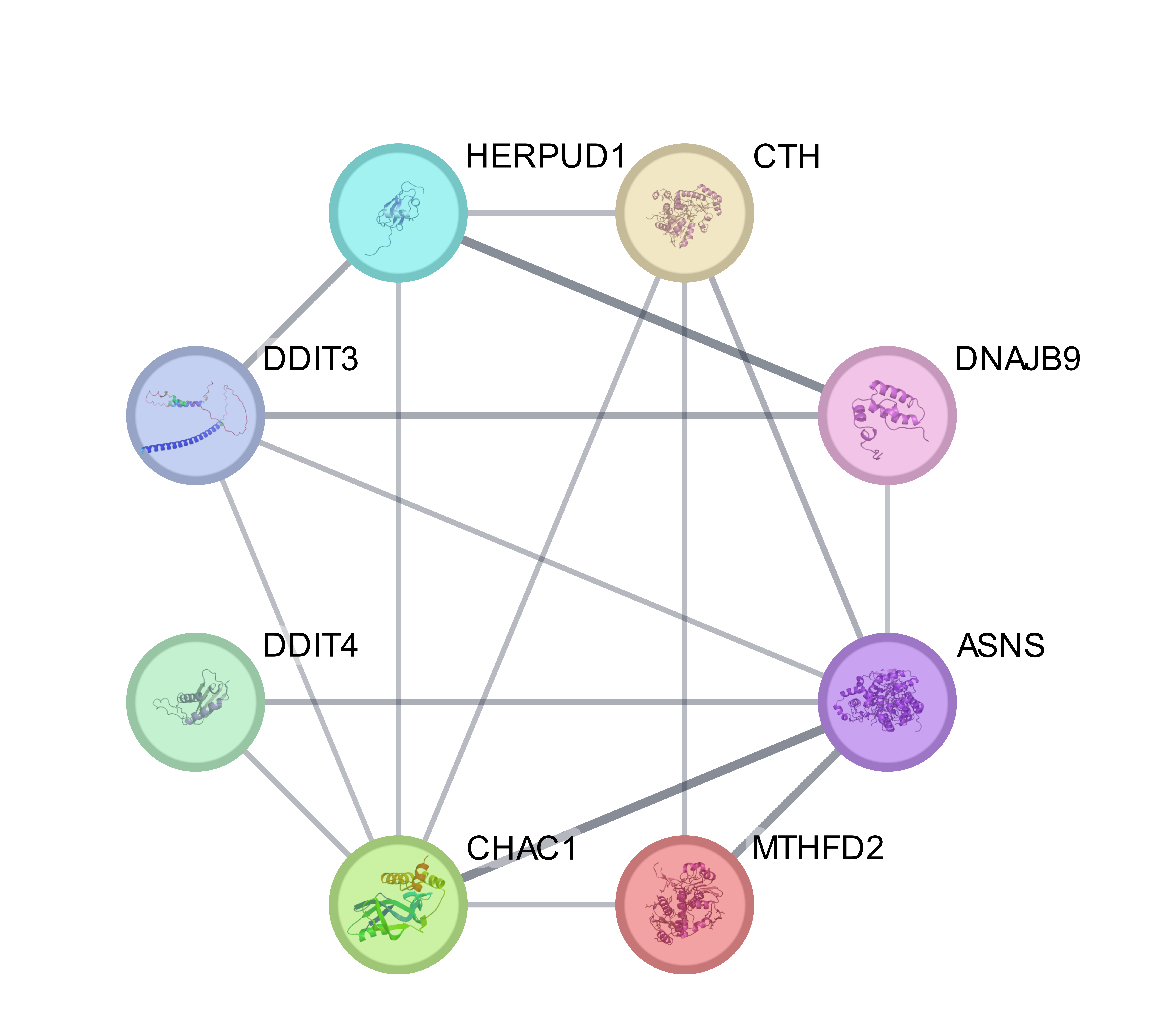

**Supplementary Figure S6. STRING-based protein–protein association network of the eight-gene host module.** Protein–protein associations among ASNS, CHAC1, CTH, DDIT3, DDIT4, DNAJB9, HERPUD1, and MTHFD2 were retrieved from the STRING database for *Homo sapiens* (taxonomy ID 9606) using a minimum required interaction score of 0.400. The network was restricted to the predefined eight module genes, with no first- or second-shell expansion. Nodes represent module proteins, and connecting edges represent STRING-supported functional protein associations; thicker edges indicate stronger combined STRING evidence. Protein structure thumbnails are displayed within nodes where available. This network was generated for biological contextualization only and was not used for gene selection, module definition, or ranking.
