## Supplementary material for "Integrative transcriptomic and microRNA analysis of a conserved host ER stress module in Zika and dengue virus infection": Supplementary Figure.pdf

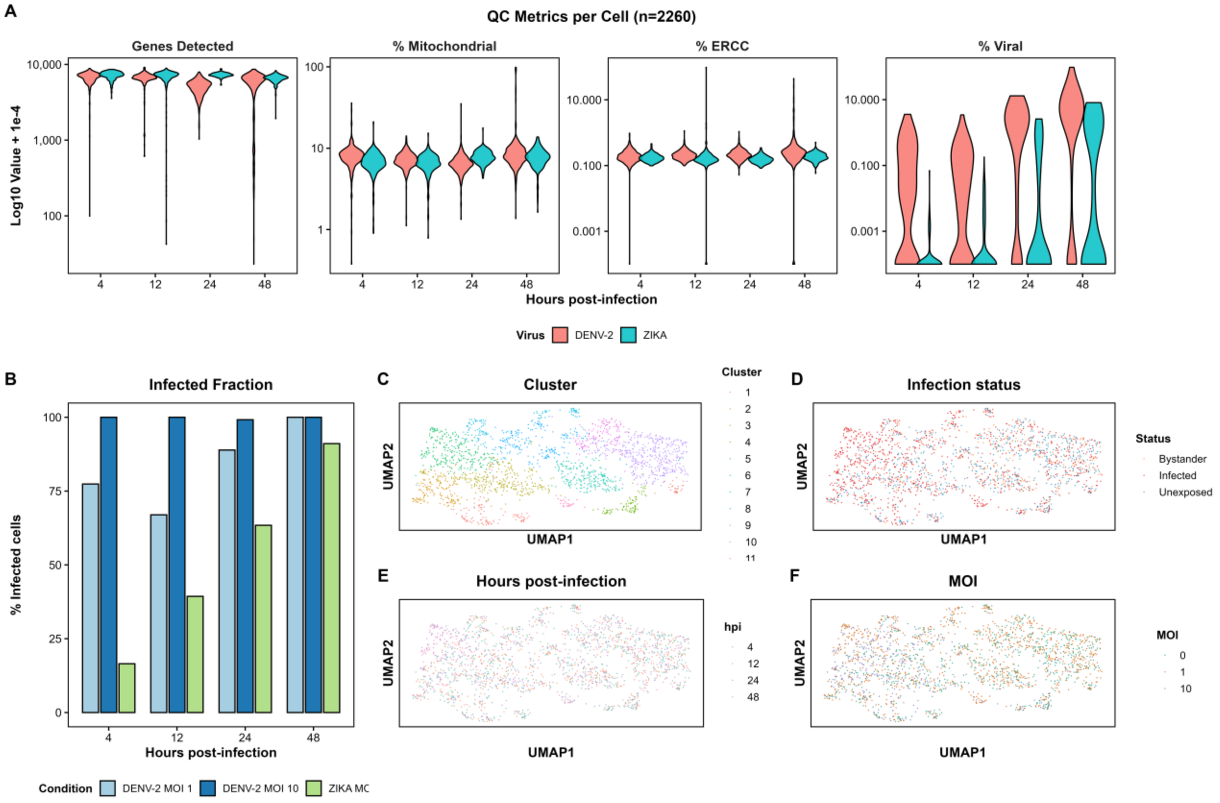



**Supplementary Figure S1. Quality control and global structure of the virus-inclusive single-cell RNA-seq dataset.** **(A)** Distribution of per-cell quality-control metrics, including detected genes, mitochondrial-read fraction, ERCC spike-in fraction, and viral RNA fraction, across infection time points and virus conditions. **(B)** Fraction of infected cells across time points and multiplicities of infection. **(C)** Principal-component representation of normalized host-gene expression. **(D)** UMAP representation of cells retained after quality-control filtering, annotated by infection-related variables.

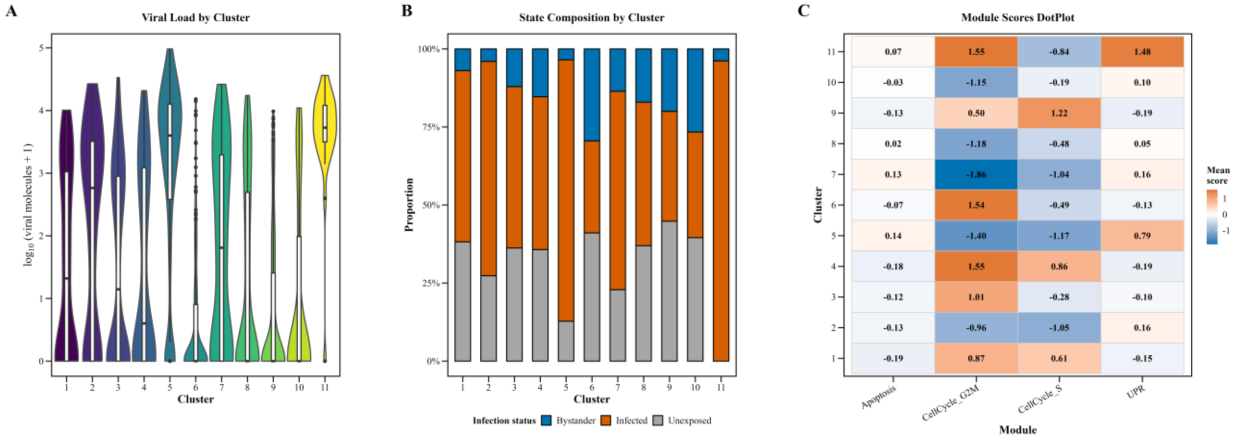



**Supplementary Figure S2. Single-cell cluster characteristics and robustness across infection states. (A)** Distribution of intracellular viral load across transcriptionally defined clusters. **(B)** Relative proportions of unexposed, bystander, and infected cells within each cluster. **(C)** Mean functional module scores across clusters for apoptosis, G2/M cell-cycle, S-phase cell-cycle, and unfolded-protein-response programs.

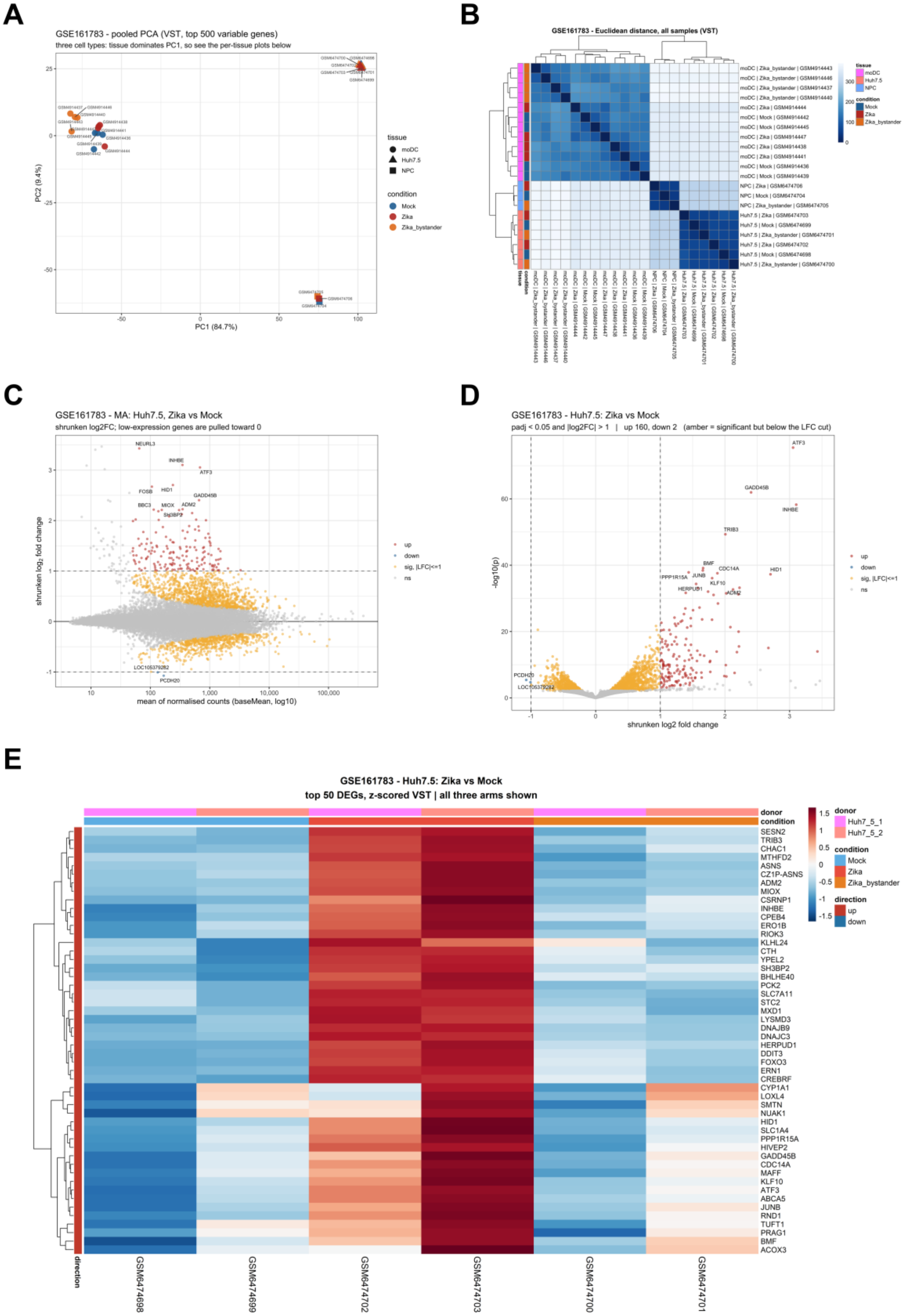

A
GSE161783 - pooled PCA (VST, top 500 variable genes)
three cell types: tissue dominates PC1, so see the per-tissue plots below
PC2 (9.4%)
25
0
-25
-50
-50
0
50
100
PC1 (84.7%)
GSM6474700
GSM6474698
GSM6474702
GSM6474703
GSM6474701
GSM6474699
GSM4914437
GSM4914446
GSM4914440
GSM4914443
GSM4914438
GSM4914447
GSM4914441
GSM4914445
GSM4914436
GSM4914439
GSM4914444
GSM4914442
GSM6474705
GSM6474706
GSM6474704
tissue
moDC
Huh7.5
NPC
condition
Mock
Zika
Zika_bystander
B
GSE161783 - Euclidean distance, all samples (VST)
moDC | Zika_bystander | GSM4914443
moDC | Zika_bystander | GSM4914446
moDC | Zika_bystander | GSM4914437
moDC | Zika_bystander | GSM4914440
moDC | Zika | GSM4914444
moDC | Mock | GSM4914442
moDC | Mock | GSM4914445
moDC | Zika | GSM4914447
moDC | Zika | GSM4914438
moDC | Zika | GSM4914441
moDC | Mock | GSM4914436
moDC | Mock | GSM4914439
NPC | Zika | GSM6474706
NPC | Mock | GSM6474704
NPC | Zika_bystander | GSM6474705
Huh7.5 | Zika | GSM6474703
Huh7.5 | Mock | GSM6474699
Huh7.5 | Zika_bystander | GSM6474701
Huh7.5 | Zika | GSM6474702
Huh7.5 | Mock | GSM6474698
Huh7.5 | Zika_bystander | GSM6474700
tissue
condition
moDC | Zika_bystander | GSM4914443
moDC | Zika_bystander | GSM4914446
moDC | Zika_bystander | GSM4914437
moDC | Zika_bystander | GSM4914440
moDC | Zika | GSM4914444
moDC | Mock | GSM4914442
moDC | Mock | GSM4914445
moDC | Zika | GSM4914447
moDC | Zika | GSM4914438
moDC | Zika | GSM4914441
moDC | Mock | GSM4914436
moDC | Mock | GSM4914439
NPC | Zika | GSM6474706
NPC | Mock | GSM6474704
NPC | Zika_bystander | GSM6474705
Huh7.5 | Zika | GSM6474703
Huh7.5 | Mock | GSM6474699
Huh7.5 | Zika_bystander | GSM6474701
Huh7.5 | Zika | GSM6474702
Huh7.5 | Mock | GSM6474698
Huh7.5 | Zika_bystander | GSM6474700
300
200
100
0
tissue
moDC
Huh7.5
NPC
condition
Mock
Zika
Zika_bystander
C
GSE161783 - MA: Huh7.5, Zika vs Mock
shrunken log2FC; low-expression genes are pulled toward 0
shrunken $log_2$ fold change
3
2
1
0
-1
10
100
1,000
10,000
100,000
mean of normalised counts (baseMean, log10)
NEURL3
INHBE
ATF3
FOSB
HID1
GADD45B
BBC3
MIOX
ADM2
SH3BP2
LOC105379282
PCDH20
up
down
sig, |LFC|<=1
ns
D
GSE161783 - Huh7.5: Zika vs Mock
padj < 0.05 and |log2FC| > 1 | up 160, down 2 (amber = significant but below the LFC cut)
-log10(p)
60
40
20
0
-1
0
1
2
3
shrunken log2 fold change
ATF3
GADD45B
INHBE
TRIB3
BMF
CDC14A
HID1
PPP1R15A
JUNB
KLF10
HERPUD1
ADM2
PCDH20
LOC105379282
up
down
sig, |LFC|<=1
ns
E
GSE161783 - Huh7.5: Zika vs Mock
top 50 DEGs, z-scored VST | all three arms shown
donor
condition
SESN2
TRIB3
CHAC1
MTHFD2
ASNS
CZ1P-ASNS
ADM2
MIOX
CSRNP1
INHBE
CPEB4
ERO1B
RIOK3
KLHL24
CTH
YPEL2
SH3BP2
BHLHE40
PCK2
SLC7A11
STC2
MXD1
LYSMD3
DNAJB9
DNAJC3
HERPUD1
DDIT3
FOXO3
ERN1
CREBRF
CYP1A1
LOXL4
SMTN
NUAK1
HID1
SLC1A4
PPP1R15A
HIVEP2
GADD45B
CDC14A
MAFF
KLF10
ATF3
ABCA5
JUNB
RND1
TUFT1
PRAG1
BMF
ACOX3
direction
GSM6474698
GSM6474699
GSM6474702
GSM6474703
GSM6474700
GSM6474701
1.5
1
0.5
0
-0.5
-1
-1.5
donor
Huh7_5_1
Huh7_5_2
condition
Mock
Zika
Zika_bystander
direction
up
down

**Supplementary Figure S3. Diagnostic evaluation of the GSE161783 bulk RNA-seq dataset.** **(A)** Principal-component analysis of variance-stabilized expression profiles across Huh7.5 and monocyte-derived dendritic cell (moDC) samples, including mock, ZIKV-infected, and uninfected-bystander conditions. **(B)** Hierarchically clustered Euclidean-distance matrix of variance-stabilized sample profiles, illustrating within-group similarity and the dominant separation between cell types. **(C)** MA plot for the Huh7.5 ZIKV-versus-mock contrast, showing shrunken log2 fold changes across the expression range. **(D)** Volcano plot for the Huh7.5 ZIKV-versus-mock comparison using the study-wide differential-expression criteria. **(E)** Heatmap of the top differentially expressed genes in the Huh7.5 comparison, based on variance-stabilized expression values.

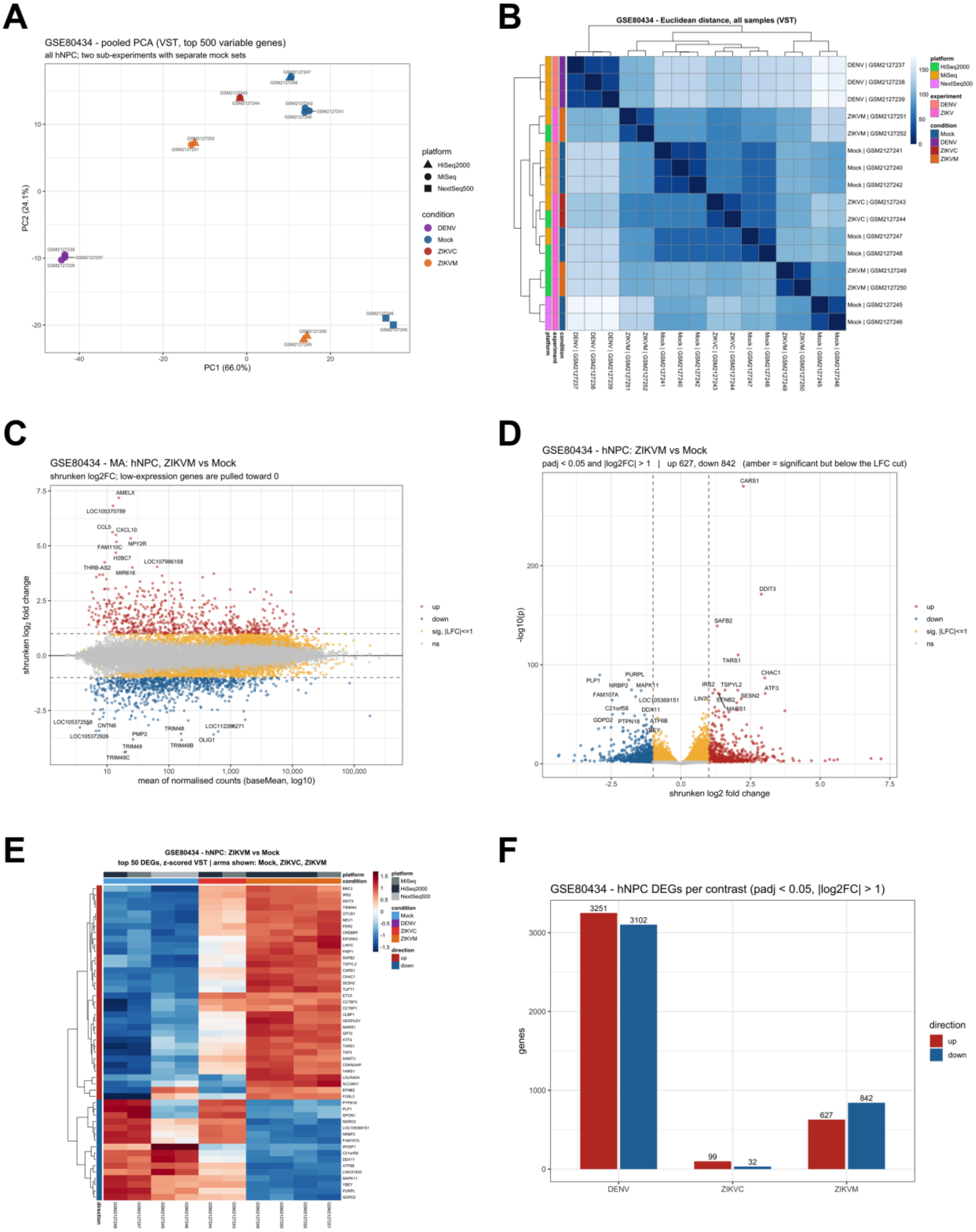


**Supplementary Figure S4. Diagnostic evaluation and differential-expression characteristics of GSE80434. (A)** Principal-component analysis of variance-stabilized expression profiles from human neural progenitor-cell samples exposed to DENV-2, Asianlineage ZIKV (ZIKV-C), African-lineage ZIKV (ZIKV-M), or corresponding mock conditions. **(B)** Hierarchically clustered Euclidean-distance matrix of variance-stabilized sample profiles. **(C)** Volcano plot illustrating differential expression for the ZIKV-M versus mock comparison under the study-wide significance criteria. **(D)** Heatmap of the top differentially expressed genes across the analyzed samples. **(E)** Numbers of significantly up- and downregulated genes identified in the DENV, ZIKV-C, and ZIKV-M contrasts using adjusted $P < 0.05$ and $|log2FC| > 1$.

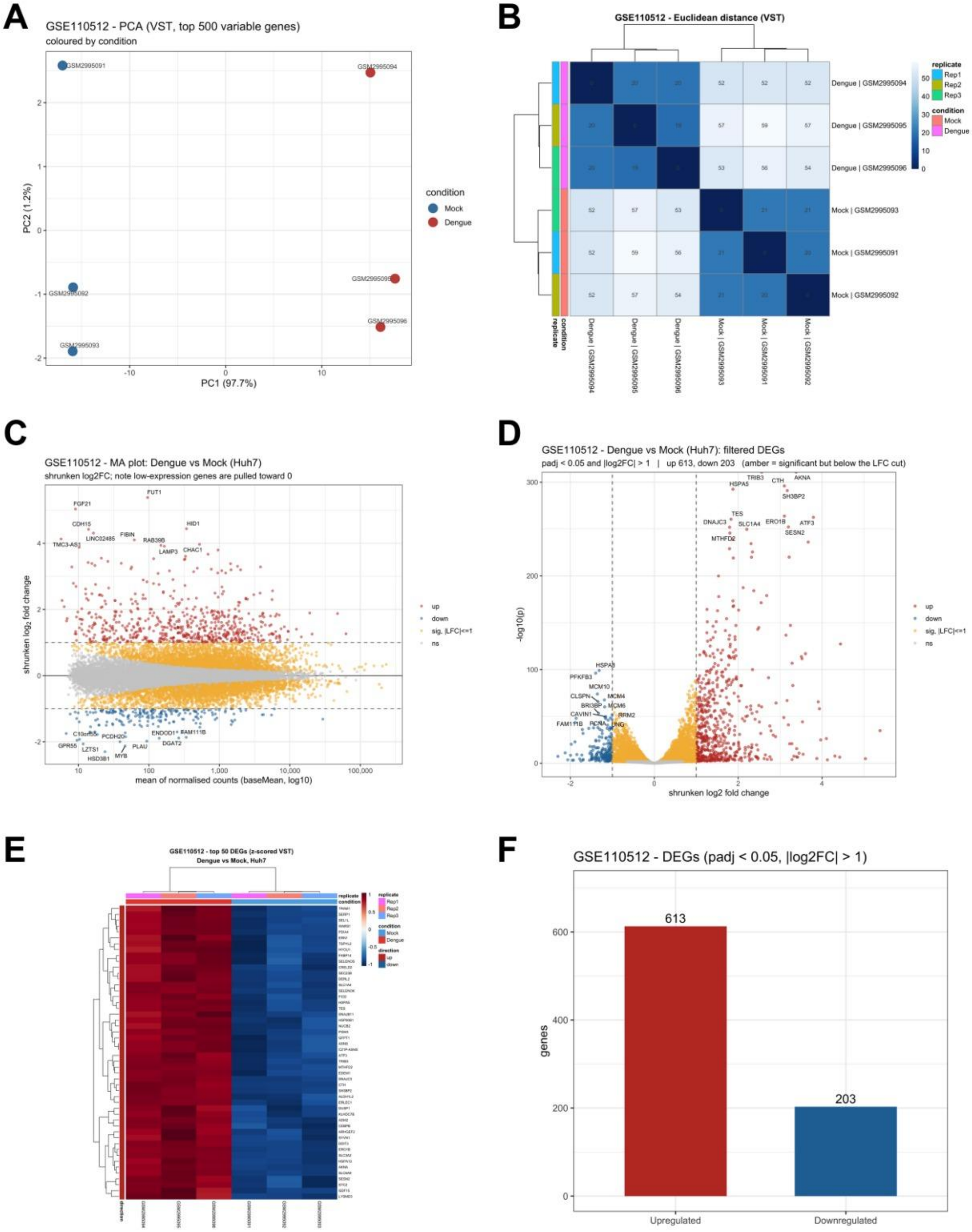


**Supplementary Figure S5. Diagnostic evaluation and differential-expression characteristics of GSE110512. (A)** Principal-component analysis of variance-stabilized expression profiles from DENV-2-infected and mock Huh7 samples. **(B)** Hierarchically clustered Euclidean-distance matrix showing sample-level similarity after variance-stabilizing transformation. **(C)** Volcano plot of the DENV-2 versus mock comparison using the study-wide differential-expression criteria of adjusted $P < 0.05$ and $|log2FC| > 1$. **(D)** Heatmap of the top differentially expressed genes across infected and mock samples. **(E)** Numbers of significantly upregulated and downregulated genes identified in the DENV-2 versus mock contrast.

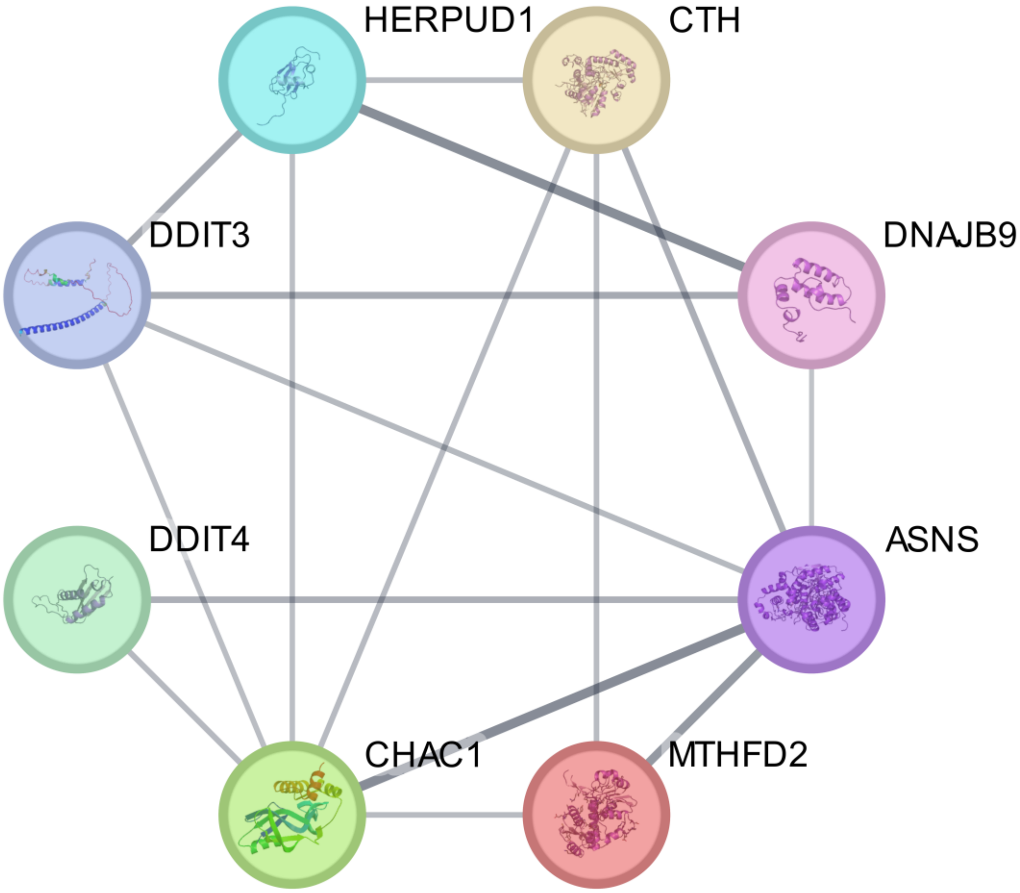


**Supplementary Figure S6. STRING-based protein–protein association network of the eight-gene host module.** Protein–protein associations among ASNS, CHAC1, CTH, DDIT3, DDIT4, DNAJB9, HERPUD1, and MTHFD2 were retrieved from the STRING database for *Homo sapiens* (taxonomy ID 9606) using a minimum required interaction score of 0.400.

The network was restricted to the predefined eight module genes, with no first- or second-shell expansion. Nodes represent module proteins, and connecting edges represent STRING-supported functional protein associations; thicker edges indicate stronger combined STRING evidence. Protein structure thumbnails are displayed within nodes where available. This network was generated for biological contextualization only and was not used for gene selection, module definition, or ranking.
