## Supplementary material for "Integrative transcriptomic and microRNA analysis of a conserved host ER stress module in Zika and dengue virus infection": Supplementary Table.docx

**Table S1. Gene-filtering criteria applied during single-cell differential-expression analysis.**

| **Filter category** | **Filter rule** | **Genes removed** | **Genes remaining** | **Rationale** |
| --- | --- | --- | --- | --- |
| Canonical ISGs | Curated list (n = 41) | 38 | 35,437 | Removal of canonical interferon-response genes before downstream candidate selection |
| Mitochondrial | Prefix MT- | 13 | 35,424 | Mitochondrial-encoded genes excluded from candidate selection |
| Ribosomal | Prefix RPL/RPS | 1,401 | 34,023 | Ribosomal protein genes excluded to reduce highly abundant housekeeping signal |
| ERCC spike-ins | Prefix ERCC- | 0 | 34,023 | Artificial spike-in features |
| Mock-plate responders | Plate-effect assessment | 0 | 34,023 | No genes removed under this criterion |
| **Total filtered** | Union of all filters | **1,452** | **34,023** | Cumulative filtering result |

**Table S2. Per-dataset differential expression across the six primary infection contrasts.**

Strict differentially expressed genes were defined as genes with adjusted P < 0.05 and |shrunken log2FC| > 1. “Tested” denotes genes with non-NA adjusted P values after DESeq2 independent filtering; therefore, the number of tested genes may differ among contrasts from the same dataset despite identical preprocessing. To reduce the influence of large fold changes associated with very low-abundance transcripts, the reported top inducer was defined as the strict upregulated gene with the largest positive shrunken log2 fold change among genes with baseMean ≥ 20. The baseMean ≥ 20 criterion was used only for descriptive selection of the top inducer and did not affect differential-expression testing or the definition of strict DEGs.

| Contrast | Cell model | Tested | Strict DEGs | Up | Down | Top inducer* | shrunken log2FC | baseMean |
| --- | --- | --- | --- | --- | --- | --- | --- | --- |
| GSE80434 DENV-2 vs mock | hNPC | 21,573 | 6,353 | 3,251 | 3,102 | CCL20 | +10.04 | 53.15 |
| GSE80434 ZIKV-M (African) vs mock | hNPC | 21,903 | 1,469 | 627 | 842 | NPY2R | +5.34 | 24.14 |
| GSE80434 ZIKV-C (Asian) vs mock | hNPC | 17,656 | 131 | 99 | 32 | MX1 | +4.93 | 41.51 |
| GSE110512 DENV-2 vs mock | Huh7 | 16,290 | 816 | 613 | 203 | FUT1 | +5.38 | 95.65 |
| GSE161783 ZIKV vs mock | Huh7.5 | 14,822 | 162 | 160 | 2 | NEURL3 | +3.43 | 64.99 |
| GSE161783 ZIKV vs mock | moDC | 18,024 | 1,245 | 747 | 498 | IFNB1 | +10.23 | 35.60 |

*Top inducer: strict upregulated gene with the largest positive shrunken log2FC among genes with baseMean ≥ 20.

**Table S3. Composition and directional classification of the 23-gene single-cell cross-virus consensus signature.**

The 23 genes shared between the ZIKV and DENV single-cell consensus sets were classified according to their regulatory direction across both viruses The 18 co-upregulated genes constituted the single-cell-derived co-upregulated signature used for the infected-versus-bystander analysis in Figure 4. Membership in the final eight-gene cross-platform module is indicated separately.

| **Gene** | **Direction across ZIKV and DENV** | **Included in 18-gene module** | **Included in final 8-gene module** |
| --- | --- | --- | --- |
| **HSPA5** | Co-upregulated | Yes | No |
| **HERPUD1** | Co-upregulated | Yes | Yes |
| **MTHFD2** | Co-upregulated | Yes | Yes |
| **ASNS** | Co-upregulated | Yes | Yes |
| **DNAJC3** | Co-upregulated | Yes | No |
| **GARS1** | Co-upregulated | Yes | No |
| **TARS1** | Co-upregulated | Yes | No |
| **SELENOK** | Co-upregulated | Yes | No |
| **CTH** | Co-upregulated | Yes | Yes |
| **SDF2L1** | Co-upregulated | Yes | No |
| **DNAJB9** | Co-upregulated | Yes | Yes |
| **CHAC1** | Co-upregulated | Yes | Yes |
| **SELENOS** | Co-upregulated | Yes | No |
| **PSAT1** | Co-upregulated | Yes | No |
| **CDK2AP2** | Co-upregulated | Yes | No |
| **DDIT4** | Co-upregulated | Yes | Yes |
| **DDIT3** | Co-upregulated | Yes | Yes |
| **SHMT2** | Co-upregulated | Yes | No |
| **NUCKS1** | Co-downregulated | No | No |
| **DHCR24** | Co-downregulated | No | No |
| **LSM3** | Co-downregulated | No | No |
| **FGA** | Co-downregulated | No | No |
| **SLC43A1** | Discordant | No | No |

**Table S4. Bystander-control analysis of the single-cell-derived 18-gene co-upregulated signature in GSE161783.**

| **Cell model** | **Comparison** | **Mean NES: first condition** | **Mean NES: reference condition** | **Genome-wide strict DEGs** | **Strict DEGs within 18-gene signature** | **FDR** | **Interpretation** |
| --- | --- | --- | --- | --- | --- | --- | --- |
| Huh7.5 | Infected vs Mock | 1.417 | 0.930 | 162 | 10 of 18 | — | Descriptively higher in infected cells; no formal inference because n = 2 per condition |
| Huh7.5 | Bystander vs Mock | 0.969 | 0.930 | 0 | 0 of 18 | — | Descriptive only; no formal inference because n = 2 per condition |
| Huh7.5 | Infected vs Bystander | 1.417 | 0.969 | — | — | — | Descriptive only; no formal inference because n = 2 per condition |
| moDC | Infected vs Mock | 0.209 | 0.162 | 1,245 | 1 of 18 (PSAT1) | **0.017** | Significant after Benjamini–Hochberg correction |
| moDC | Bystander vs Mock | 0.189 | 0.162 | 3,087 | 2 of 18 (MTHFD2, PSAT1) | **0.348** | Not significant |
| moDC | Infected vs Bystander | 0.209 | 0.189 | — | — | **0.348** | Not significant |

***Note:*** *NES, normalized enrichment score. Strict DEGs were defined as adjusted P < 0.05 and |shrunken log2FC| > 1. The Huh7.5 arm contained two biological replicates per condition; module-score differences were therefore summarized descriptively and were not interpreted inferentially. The moDC arm contained four matched donors, and module-level comparisons were performed using two-sided paired t-tests. P values from the three moDC pairwise comparisons were adjusted together using the Benjamini–Hochberg procedure.*

Table S5. Functional over-representation of the unified eight-gene module.

Selected terms shown; the complete output of 126 Gene Ontology, 4 KEGG, and 20 Reactome terms passing an adjusted P-value threshold of 0.05 is provided in Supplementary File 1.

| **Source** | **Identifier** | **Term** | **Ratio** | **Fold** | **Adj. P** | **Module genes** |
| --- | --- | --- | --- | --- | --- | --- |
| GO BP | GO:0006986 | Response to unfolded protein | 5/8 | 81.2 | 2.79 × 10⁻⁷ | CTH, DDIT3, HERPUD1, DNAJB9, CHAC1 |
| GO BP | GO:0035966 | Response to topologically incorrect protein | 5/8 | 73.1 | 2.79 × 10⁻⁷ | CTH, DDIT3, HERPUD1, DNAJB9, CHAC1 |
| GO BP | GO:0034976 | Response to endoplasmic reticulum stress | 5/8 | 43.8 | 2.28 × 10⁻⁶ | CTH, DDIT3, HERPUD1, DNAJB9, CHAC1 |
| GO BP | GO:0030968 | ER unfolded protein response | 4/8 | 101.3 | 2.28 × 10⁻⁶ | CTH, DDIT3, HERPUD1, DNAJB9 |
| GO BP | GO:0070059 | Intrinsic apoptotic signaling in response to ER stress | 3/8 | 112.2 | 6.70 × 10⁻⁵ | DDIT3, HERPUD1, CHAC1 |
| GO BP | GO:0097193 | Intrinsic apoptotic signalling pathway | 4/8 | 32.0 | 1.15 × 10⁻⁴ | DDIT3, HERPUD1, DDIT4, CHAC1 |
| KEGG | hsa04156 | Integrated stress response signalling | 3/7 | 56.1 | 3.51 × 10⁻⁴ | DDIT3, DDIT4, CHAC1 |
| KEGG | hsa00670 | One-carbon pool by folate | 2/7 | 69.0 | 0.00415 | MTHFD2, CTH |
| KEGG | hsa01230 | Biosynthesis of amino acids | 2/7 | 35.9 | 0.01023 | CTH, ASNS |
| KEGG | hsa04141 | Protein processing in the endoplasmic reticulum | 2/7 | 15.4 | 0.04063 | DDIT3, HERPUD1 |
| Reactome | R-HSA-9648895 | Response of EIF2AK1 (HRI) to heme deficiency | 3/8 | 282.2 | 2.0 × 10⁻⁶ | DDIT3, ASNS, CHAC1 |
| Reactome | R-HSA-380994 | ATF4 activates genes in response to ER stress | 3/8 | 264.5 | 2.0 × 10⁻⁶ | DDIT3, ASNS, HERPUD1 |
| Reactome | R-HSA-381119 | Unfolded protein response (UPR) | 4/8 | 68.0 | 2.0 × 10⁻⁶ | DDIT3, ASNS, HERPUD1, DNAJB9 |
| Reactome | R-HSA-381042 | PERK regulates gene expression | 3/8 | 201.6 | 2.0 × 10⁻⁶ | DDIT3, ASNS, HERPUD1 |
| Reactome | R-HSA-9633012 | Response of EIF2AK4 (GCN2) to amino-acid deficiency | 2/8 | 29.7 | 0.00992 | DDIT3, ASNS |
| Reactome | R-HSA-1614603 | Cysteine formation from homocysteine | 1/8 | 470.3 | 0.00992 | CTH |
| Reactome | R-HSA-8963693 | Aspartate and asparagine metabolism | 1/8 | 128.3 | 0.01978 | ASNS |

**Table S6. Shared miRNAs and their experimentally supported targets within the eight-gene module.**

Eight miRNAs reported in both ZIKV and DENV contexts contributed 11 experimentally supported interactions covering six of the eight module genes.

| **miRNA** | **Module genes targeted** | **n** |
| --- | --- | --- |
| hsa-miR-17-5p | ASNS, DNAJB9 | 2 |
| hsa-miR-192-5p | CTH, DNAJB9 | 2 |
| hsa-miR-93-5p | DNAJB9, HERPUD1 | 2 |
| hsa-let-7b-5p | HERPUD1 | 1 |
| hsa-miR-140-3p | DDIT4 | 1 |
| hsa-miR-30e-5p | MTHFD2 | 1 |
| hsa-miR-361-3p | DDIT4 | 1 |
| hsa-miR-548ag | DDIT4 | 1 |
| **Total** | **ASNS (1), CHAC1 (0), CTH (1), DDIT3 (0), DDIT4 (3), DNAJB9 (3), HERPUD1 (2), MTHFD2 (1)** | **11** |

**Table S7. Pair-level predicted miRNA–viral RNA interaction summary for the eight shared module-targeting miRNAs across ZIKV PRVABC59, ZIKV MR766, and DENV-2 NGC.**

| miRNA_ID | Viral_Reference | Site_Count | Mean_MFE | Median_MFE | Strongest_Site_MFE |
| --- | --- | --- | --- | --- | --- |
| hsa-miR-17-5p | ZIKV PRVABC59 | 4 | -8.85 | -8.9 | -9.2 |
| hsa-miR-17-5p | ZIKV MR766 | 6 | -8.77 | -8.8 | -9 |
| hsa-miR-17-5p | DENV-2 NGC | 3 | -10.83 | -11.3 | -16.2 |
| hsa-miR-192-5p | ZIKV PRVABC59 | 5 | -10.26 | -10.3 | -12.7 |
| hsa-miR-192-5p | ZIKV MR766 | 4 | -8.55 | -9.1 | -9.1 |
| hsa-miR-192-5p | DENV-2 NGC | 6 | -9.57 | -8.2 | -14.6 |
| hsa-miR-93-5p | ZIKV PRVABC59 | 4 | -8.72 | -8.95 | -9.5 |
| hsa-miR-93-5p | ZIKV MR766 | 6 | -10.35 | -10.1 | -13.3 |
| hsa-miR-93-5p | DENV-2 NGC | 3 | -9.33 | -9.6 | -13.4 |
| hsa-let-7b-5p | ZIKV PRVABC59 | 0 |  |  |  |
| hsa-let-7b-5p | ZIKV MR766 | 2 | -11.4 | -11.4 | -12.9 |
| hsa-let-7b-5p | DENV-2 NGC | 3 | -12.4 | -13.1 | -13.1 |
| hsa-miR-140-3p | ZIKV PRVABC59 | 4 | -17.68 | -19.4 | -19.5 |
| hsa-miR-140-3p | ZIKV MR766 | 4 | -14.58 | -14.8 | -15.6 |
| hsa-miR-140-3p | DENV-2 NGC | 3 | -13.13 | -13.3 | -13.3 |
| hsa-miR-30e-5p | ZIKV PRVABC59 | 9 | -6.07 | -5.2 | -9.2 |
| hsa-miR-30e-5p | ZIKV MR766 | 8 | -6.82 | -5.85 | -10.9 |
| hsa-miR-30e-5p | DENV-2 NGC | 4 | -8.12 | -8.25 | -8.7 |
| hsa-miR-361-3p | ZIKV PRVABC59 | 9 | -14.97 | -14.8 | -18.8 |
| hsa-miR-361-3p | ZIKV MR766 | 11 | -17.24 | -18.7 | -19.9 |
| hsa-miR-361-3p | DENV-2 NGC | 7 | -13.54 | -14.2 | -15.4 |
| hsa-miR-548ag | ZIKV PRVABC59 | 2 | -8.35 | -8.35 | -8.8 |
| hsa-miR-548ag | ZIKV MR766 | 4 | -7.25 | -7.5 | -7.5 |
| hsa-miR-548ag | DENV-2 NGC | 1 | -6.5 | -6.5 | -6.5 |

**Table S8. Reciprocal cross-virus miRNA candidates with experimentally supported module targets and predicted viral-RNA genomic coverage.**

All 23 candidates shown passed the host-module targeting and reciprocal viral-RNA prediction steps. Predicted genomic coverage is reported descriptively and was not used as an additional inclusion criterion. Literature contextualization for these candidates is provided in Supplementary Table S8.

| **No.** | **miRNA** | **Direction** | **Module gene target(s)** | **Predicted genomic partitions** |
| --- | --- | --- | --- | --- |
| 1 | hsa-miR-16-5p | DENV → ZIKV | ASNS, CHAC1, MTHFD2 | CDS and 3′UTR (ZIKV references) |
| 2 | hsa-miR-26a-5p | DENV → ZIKV | CHAC1, DDIT4 | CDS and 3′UTR (ZIKV references) |
| 3 | hsa-miR-30c-5p | DENV → ZIKV | DDIT4 | CDS and 3′UTR (ZIKV references) |
| 4 | hsa-miR-194-5p | DENV → ZIKV | CHAC1 | CDS only (ZIKV references) |
| 5 | hsa-miR-429 | DENV → ZIKV | DDIT4, DNAJB9 | CDS only (ZIKV references) |
| 6 | hsa-miR-491-5p | DENV → ZIKV | CHAC1 | CDS and 3′UTR (ZIKV references) |
| 7 | hsa-miR-655-3p | DENV → ZIKV | DDIT4 | CDS and 3′UTR (ZIKV references) |
| 8 | hsa-miR-101-3p | ZIKV → DENV | DDIT4 | DENV-2 CDS only |
| 9 | hsa-miR-124-3p | ZIKV → DENV | DDIT4 | DENV-2 CDS only |
| 10 | hsa-miR-129-5p | ZIKV → DENV | MTHFD2 | DENV-2 CDS only |
| 11 | hsa-miR-142-3p | ZIKV → DENV | CHAC1, DDIT3 | DENV-2 CDS only |
| 12 | hsa-miR-144-3p | ZIKV → DENV | CHAC1 | DENV-2 CDS only |
| 13 | hsa-miR-146a-5p | ZIKV → DENV | DNAJB9 | DENV-2 CDS only |
| 14 | hsa-miR-146b-5p | ZIKV → DENV | MTHFD2 | DENV-2 CDS and 3′UTR |
| 15 | hsa-miR-153-3p | ZIKV → DENV | DDIT4 | DENV-2 CDS only |
| 16 | hsa-miR-183-5p | ZIKV → DENV | ASNS | DENV-2 CDS only |
| 17 | hsa-miR-203a-3p | ZIKV → DENV | DDIT4 | DENV-2 CDS only |
| 18 | hsa-miR-214-3p | ZIKV → DENV | MTHFD2 | DENV-2 CDS only |
| 19 | hsa-miR-218-5p | ZIKV → DENV | DNAJB9 | DENV-2 CDS only |
| 20 | hsa-miR-221-3p | ZIKV → DENV | DDIT4 | DENV-2 CDS only |
| 21 | hsa-miR-222-3p | ZIKV → DENV | DDIT4 | DENV-2 CDS only |
| 22 | hsa-miR-335-5p | ZIKV → DENV | CHAC1, CTH, DDIT3, DNAJB9, HERPUD1 | DENV-2 CDS only |
| 23 | hsa-miR-370-3p | ZIKV → DENV | HERPUD1 | DENV-2 CDS only |

**Table S9. Literature contextualization of the 23 reciprocal cross-virus miRNA candidates.**

| **Sl. No.** | **miRNA** | **Direction** | **ZIKV** | **DENV** |
| --- | --- | --- | --- | --- |
| 1 | hsa-miR-16-5p | DENV → ZIKV | Yes (Tabari et al., 2020) | Yes (Saini et al., 2020) |
| 2 | hsa-miR-26a-5p | DENV → ZIKV | No | Yes (Saini et al., 2020) |
| 3 | hsa-miR-30c-5p | DENV → ZIKV | Yes (Carvalho-Silva et al., 2022) | No |
| 4 | hsa-miR-101-3p | ZIKV → DENV | Yes (Bhardwaj and Singh, 2021) | Yes (Li et al., 2024) |
| 5 | hsa-miR-124-3p | ZIKV → DENV | Yes (Dang et al., 2019) | No |
| 6 | hsa-miR-142-3p | ZIKV → DENV | Yes (Carvalho-Silva et al., 2022) | No (isomiR) (de Oliveira et al., 2021) |
| 7 | hsa-miR-146a-5p | ZIKV → DENV | Yes (Carvalho-Silva et al., 2022) | Yes (Wu et al., 2013) |
| 8 | hsa-miR-146b-5p | ZIKV → DENV | Yes (Carvalho-Silva et al., 2022) | Yes (Li et al., 2024) |
| 9 | hsa-miR-194-5p | DENV → ZIKV | Yes (Kozak et al., 2017) | No |
| 10 | hsa-miR-214-3p | ZIKV → DENV | No | Yes (Tambyah et al., 2016) |
| 11 | hsa-miR-218-5p | ZIKV → DENV | Yes (Tabari et al., 2020) | Yes (Tambyah et al., 2016) |
| 12 | hsa-miR-221-3p | ZIKV → DENV | Yes (Tabari et al., 2020) | No |
| 13 | hsa-miR-491-5p | DENV → ZIKV | No | Yes (Tambyah et al., 2016) |
| 14 | hsa-miR-129-5p | ZIKV → DENV | Yes (Dutta et al., 2026) | No |
| 15 | hsa-miR-144-3p | ZIKV → DENV | No | No (isomiR) (de Oliveira et al., 2021) |
| 16 | hsa-miR-153-3p | ZIKV → DENV | Yes (Seong et al., 2020) | No |
| 17 | hsa-miR-183-5p | ZIKV → DENV | No | Yes (Zheng et al., 2020) |
| 18 | hsa-miR-203a-3p | ZIKV → DENV | Yes (Messias et al., 2020) | Yes (Kumar et al., 2026) |
| 19 | hsa-miR-222-3p | ZIKV → DENV | Yes (Pylro et al., 2016) | No |
| 20 | hsa-miR-335-5p | ZIKV → DENV | Yes (Pylro et al., 2016) | No |
| 21 | hsa-miR-370-3p | ZIKV → DENV | No | Yes (Ouyang et al., 2016) |
| 22 | hsa-miR-429 | DENV → ZIKV | No | No |
| 23 | hsa-miR-655-3p | DENV → ZIKV | No | No |
